# Deciphering the distribution of steroids in human adrenocortical tissues using on-tissue derivatization and MALDI-FT-ICR imaging

**DOI:** 10.64898/2026.12.07.771832

**Authors:** Fidéline Bonnet-Serrano, Louis Thomeret, Florian Violon, Victor Gravand, Karine Perlemoine, Maryline Favier, Paul Renquet, Anne Jouinot, Jérôme Bertherat, Guillaume Assié, Edith Nicol, David Touboul

## Abstract

Spatial analysis of adrenal steroids can complement measurements of circulating hormones and tissue extracts. We applied matrix-assisted laser desorption/ionization Fourier transform ion cyclotron resonance mass spectrometry imaging (MALDI-FT-ICR MSI), combined with on-tissue Girard T or Girard P derivatization, to histologically non-neoplastic cortex from two human adrenal glands. Derivatization enabled detection of ten steroid-compatible molecular-formula features including precursors, corticosteroids and androgen-related metabolites. Exact mass and characteristic derivative fragmentation supported the annotations but did not distinguish all steroid isomers. Features annotated to pregnenolone, hydroxypregnenolone and dehydroepiandrosterone were enriched in the inner cortex, whereas progesterone-related and corticosteroid features showed broader distributions extending into the zona fasciculata. Lipid ion images provided complementary anatomical contrast on adjacent sections. Girard P shifted the cortisol derivative away from an interference observed with Girard T. This exploratory study documents extended spatial steroid patterns in human adrenal cortex compared to the literature and provides a basis for evaluation in larger cohorts and adrenocortical tumors.

## Introduction

Adrenal steroidogenesis proceeds through a canonical linear cascade of enzymatic reactions that uses cholesterol as the initial substrate and yields distinct bioactive end products according to zone-specific enzyme expression. The adrenal cortex exhibits well-defined functional zonation with three concentric layers arranged from the periphery to the center: the zona glomerulosa (ZG), zona fasciculata (ZF), and zona reticularis (ZR). These zones predominantly synthesize aldosterone (mineralocorticoids), cortisol (glucocorticoids), and androgens, respectively (Figure S1). However, steroidogenesis is more complex than this strictly linear model. Many steroidogenic enzymes display substrate promiscuity, giving rise to various metabolites. For example, CYP11B1, the 11β-hydroxylase catalyzing the terminal step of cortisol biosynthesis (conversion of 11-deoxycortisol to cortisol), also hydroxylates androstenedione and testosterone (androgens) to form 11-hydroxyandrostenedione and 11-hydroxytestosterone, respectively (Figure S1) ^1^. The spatial distributions of endogenous steroid intermediates provide information complementary to enzyme expression and bulk tissue steroid measurements. Their simultaneous visualization across the human adrenal cortex remains analytically challenging, particularly for low-abundance compounds and unresolved isomers.

Mass spectrometry imaging (MSI) uniquely enables label-free mapping of up to several tens to hundreds chemical species directly from tissue sections, yielding spatially resolved metabolomic data ^2^. In particular, matrix-assisted laser desorption/ionization (MALDI) MSI offers the highest sensitivity compared to other MSI techniques with a reasonable spatial resolution from 2 to 50 μm. Ultrahigh mass resolving power, accessible on Fourier transform ion cyclotron resonance (FT-ICR) or Orbitrap instruments, can help distinguish closely spaced isobaric ions supporting confident annotation across major lipid classes—including phospholipids, sphingolipids, and di-/triacylglycerols—present at the tissue surface, but neither alone distinguishes constitutional or stereochemical isomers. ^3–6^. Gas-phase ion mobility provides a complementary separation dimension on appropriately equipped instruments.

Previous mass spectrometry imaging studies have established the feasibility of mapping selected steroids directly in adrenal tissue (Table S1). Girard T derivatization combined with MALDI-FT-ICR MSI enabled the localization of corticosterone and 11-dehydrocorticosterone in rat adrenal glands,^1^ while imaging of human adrenal cortex without derivatization revealed sulfated steroids and sterols.^2^ Subsequent studies mapped corticosteroids in aldosterone-producing lesions and used tandem MSI to distinguish selected structural isomers.^3–5^ Untargeted MSI of cortisol-producing adenomas and more recent imaging within a multiomics study further demonstrated steroid-related molecular heterogeneity in human adrenal tumors.^7,10^

Methodological developments include hydrazide-based reactive matrices for rat adrenal tissue and platinum-assisted Matrix-Enhanced Surface-Assisted Laser Desorption/Ionization (ME-SALDI) imaging of porcine adrenal steroids.^9,11^ These studies differ in tissue preparation, chemical coverage and identification specificity; consequently, the number of steroid names associated with a mass channel should be distinguished from the number of independently resolved features. The spatial relationships between upstream precursors, androgen-related species and corticosteroids nevertheless remain incompletely characterized in non-neoplastic human adrenal cortex. Here, we combined on-tissue Girard T and Girard P derivatization with MALDI-FT-ICR MSI to extend coverage across these biosynthetic groups and examine their distributions in relation to cortical anatomy.

## Materials and Methods

### Patients

Two samples of normal human adrenal tissue adjacent to a pheochromocytoma and to an aldosterone-producing adenoma (sample 1, sample 2), respectively, as well as a sample of pheochromocytoma (sample 3) were analyzed.

Signed informed consent for tumor analysis and access to clinical data was obtained from each patient as part of the protocol Comete Care, reviewed and approved by the Institutional Review Board of Cochin Hospital and Ile de France (Comité de Protection des Personnes Ouest IV Nantes N° 2022-A00663-40).

### Preparation of tissue samples and tissue sectioning

After ablation, tissue samples were immediately dissected, fresh-frozen in liquid nitrogen in plastic cassettes and stored at -80°C until process.

After embedding in OCT (Optimal Cutting Temperature), fresh-frozen tissue samples were cut into 15-μm sections using a cryostat at −30°C (CM 1860 UV, LEICA Biosystems, Nanterre, France) and mounted onto conductive indium-tin-oxide–coated MALDI target glass slides (LaserBio Labs, France).

### In situ chemical derivatization and matrix application

*In situ* chemical derivatization was performed with two different Girard reagents: Girard T and Girard P (Sigma-Aldrich, Taufkirchen, Germany), both prepared at a concentration of 10 mg/mL in methanol/acetic acid 80/20 (v/v). The α-cyano-4-hydroxycinnamic acid (Sigma-Aldrich, Taufkirchen, Germany) matrix solution was prepared at 10 mg/mL in water/acetonitrile 50/50 (v/v) with the addition of trifluoroacetic acid (0.1%), for improving the ionization in the positive mode.

The Girard (T or P) and the matrix solutions were sprayed on the tissue sections using an iMLayer^TM^ AERO automatic sprayer (Shimadzu, Kyoto, Japan) at room temperature. The application of the Girard solution was first performed at a flow rate of 15 μL/min for a total of 20 layers. The tissue sections were then kept at room temperature for one hour. The application of the matrix solution was then performed at a flow rate of 60 μL/min for a total of 8 layers. Both Girard T and Girard P derivatization were performed on consecutive tissue sections from each of the two adrenal specimens.

### MALDI-MSI analysis

MALDI-MSI measurement was performed on a Bruker SolarixXR 9.4T FT-ICR-MS (Bruker Daltonics). The MALDI-MSI data were acquired over a mass range of *m/z* 100 to 1950, in the positive ionization mode with 30-μm spatial resolution using 50 laser shots at a frequency of 20 Hz, using 4 Mpoints per transient, with a mass resolving power of approximately 400,000 at *m/z* 200. The system was calibrated externally using electrospray source in positive mode, before each acquisition, using the Tuning Mix solution (Agilent Technologies).

### On-tissue MALDI tandem-mass spectrometry

On-tissue tandem mass spectrometry (MS/MS) by MALDI-FT-ICR MS experiments were performed at a collision energy of 25 eV and a selection window of 1 uma to confirm the derivatization of the steroids of interest.

### Data analysis

Data and tissue segmentation were processed using SCiLS Lab 2025b Pro (Bruker Daltonics). Ion images were normalized to total ion current (TIC) and extracted within ± 3.5 ppm of the selected *m/z*.

Tissue segmentation used k-means algorithm after weak denoising of the data using all annotated steroids and lipids (Tables 1 and S2) as features, and k=5.

## Results

### Lipids imaging in normal human adrenal cortex

The lipids average mass spectrum was generated on a region of interest of the normal adrenal tissue (sample 1). Several lipid species belonging to diverse classes were identified: sphingomyelins (SM), phosphatidylcholines (PC), phosphatidylserines (PS), triglycerides (TG) as well as phosphatidic acids (PA) (Table S2; Figure 1). Lipids were detectable as protonated species [M+H]^+^, sodium adducts [M+Na]^+^ and potassium adducts [M+K]^+^. Some species were also detected under their Girard T or P-derivatized form, both Girard derivatization being performed on consecutive sections.

**Figure 1.**
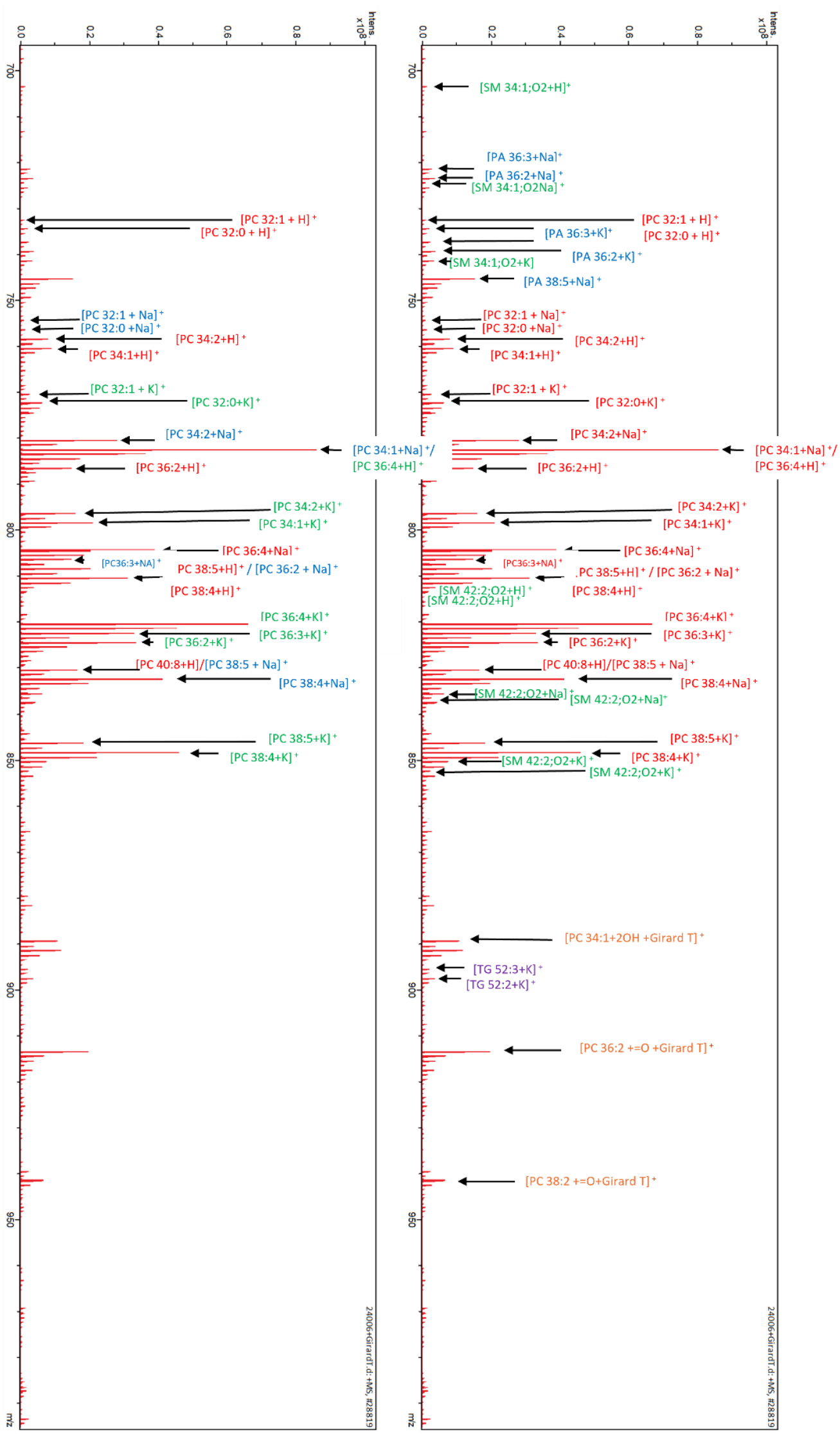
Positive-ion MALDI-FT-ICR mass spectra from a Girard T-treated adrenal section. (A) Overview of selected lipid-compatible features. (B) Selected phosphatidylcholine-compatible features annotated as protonated, sodiated or potassiated ions. Annotations indicate the supported composition level; alternative isobaric assignments are listed in Table S1. Protonated species [M+H]^+^ in red, sodium adducts [M+Na]^+^ in blue and potassium adducts [M+K]^+^ in green.

Lipid MSI delineated adrenal cortical regions concordant with H&E staining—from center to periphery: perivascular region, ZR, ZF, ZG, adrenal capsule, and periadrenal adipose tissue (Figure 2). Without exogenous labels, ion images provided sharp, zone-specific contrast that paralleled morphological boundaries, enabling unambiguous identification of each layer. This concordance furnished internal anatomical landmarks for downstream co-registration of steroid maps and facilitated consistent comparisons across sections. Collectively, these features indicate that lipid signatures alone are sufficient to resolve cortical zonation in situ.

**Figure 2.**
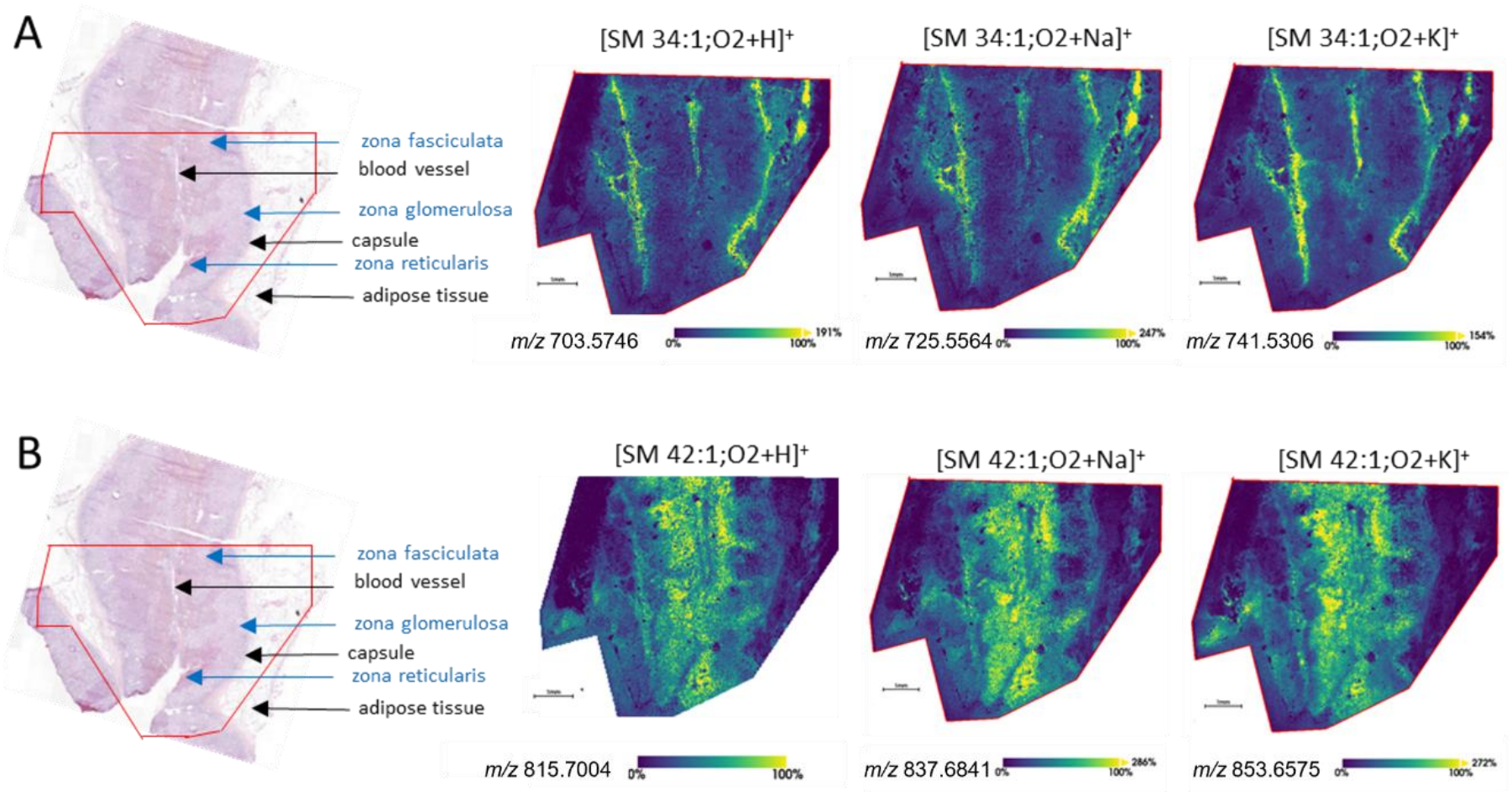
Normal adrenal section (sample 1) colored with hematoxylin-eosin (HE). The region analyzed in MALDI-FT-ICR on a consecutive section has been outlined in red. MALDI-FT-ICR SM imaging in positive mode on a consecutive section after *in situ*-derivatization with Girard T reagent followed by CHCA matrix deposition. SM were detected under three different forms from left to right protonated [M+H]^+^, sodium adduct [M+Na]^+^ and potassium adduct [M+K]^+^. A. SM 34:1;O2. B. SM42:1;O2. Scale bar correspond to 1 mm.

Lipid signals were attributed according to the literature, especially with data on porcine adrenal gland analysis by MALDI-FTMS by Wang ^16^. Within the sphingomyelins, SM 34:1;O2 was enriched in perivascular zones, in the capsule, and in periadrenal adipose tissue, whereas SM 42:1;O2 predominated in ZR and, to a lesser extent, ZF (Figure 2A–B).

Among phosphatidylcholines, PC 32:0 localized mainly in perivascular zones and to the capsule with minor signal in adipose tissue; PC 34:2 was most abundant in ZR and adipose tissue; and PC 38:4 was enriched in perivascular zones and in ZG (Figure 3A-C). Triacylglycerols (e.g., TG 52:2 and TG 52:3) were restricted to periadrenal adipose tissue (Figure 4A-B). Six signals were only observed after derivatization with Girard T or Girard P. Their attributions are trickier as a search in LIPID MAPS database using the generated chemical formula with a mass accuracy better than 2 ppm led only to the annotation of Ether-linked phosphatidylserines (PS-O) species. Nevertheless, PS-O cannot undergo derivatization reaction with Girard agent and this annotation needs to be rejected. When using HMDB database, C_44_H_82_NO_9_P chemical formula led to the putative annotation of PC(18:2(10E,12Z)+=O(9)/18:0) (HMDB0286258), *i.e.* an oxidized PC bearing a ketone function on one of the fatty acid. This attribution is relevant to the reactivity with Girard agent and oxPCs and has been confirmed with in situ MS/MS data (Figure S4). PC(18:2(10E,12Z)+=O(9)/18:0), PC(18:1-2OH/P-16:0) and PC(20:0/18:2+=O(9)) were preferentially localized to ZF and ZR (Figures 5A-B). Adrenal phospholipid composition is tightly coupled to steroidogenic capacity: shotgun and mitochondrial lipidomics demonstrate that fatty acid desaturase-2 (FADS2) drives a PUFA-rich adrenal lipidome in which arachidonic acid (ARA) is particularly abundant in phosphatidylcholine (PC) and phosphatidylethanolamine (PE), thereby increasing the pool of oxidizable acyl chains in these classes ^17^. Mechanistically, active steroid hormone synthesis renders adrenocortical cells highly susceptible to type II ferroptosis triggered by GPX4 inhibition, and this vulnerability is mitigated by upstream blockade of steroidogenesis, consistent with a central role for phospholipid peroxidation in this tissue ^18^. In particular, rat adrenals accumulate lipid peroxidation products with aging (malondialdehyde/TBARS and fluorescent adducts) ^19^, and classic vitamin E–deficiency studies show markedly increased adrenal lipid peroxidation and MDA formation, underscoring the gland’s oxidative load and susceptibility ^20^.

**Figure 3.**
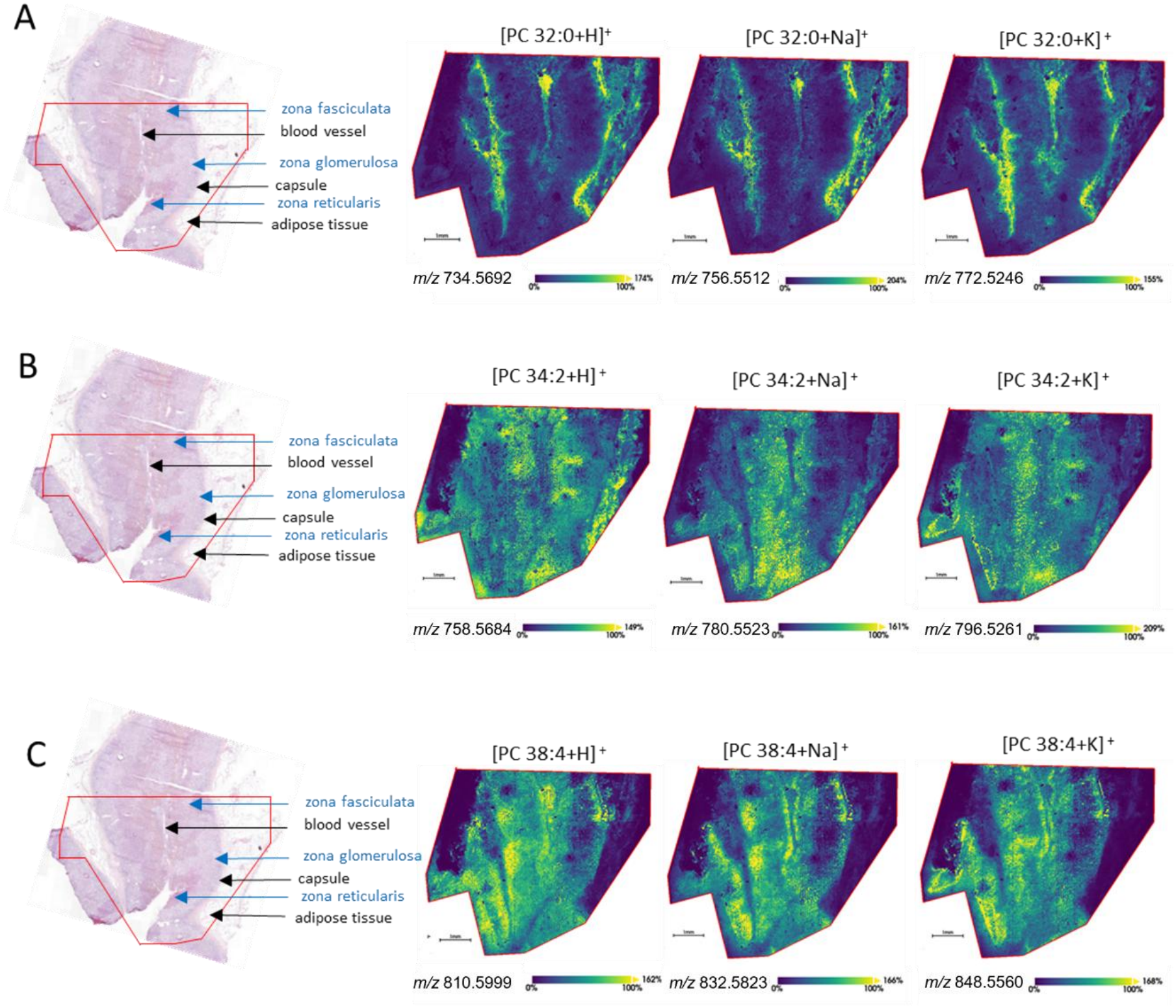
Normal adrenal section (sample 1) colored with hematoxylin-eosin (HE). The region analyzed in MALDI-FT-ICR on a consecutive section has been outlined in red. MALDI-FT-ICR imaging in positive mode on a consecutive section after in situ-derivatization with Girard T reagent followed by CHCA matrix deposition. PCs were detected under three different forms from left to right protonated [M+H]^+^, sodium adduct [M+Na]^+^ and potassium adduct [M+K]^+^. A. PC32:0. B. PC34:2. C. PC38:4. Scale bar correspond to 1 mm.

**Figure 4.**
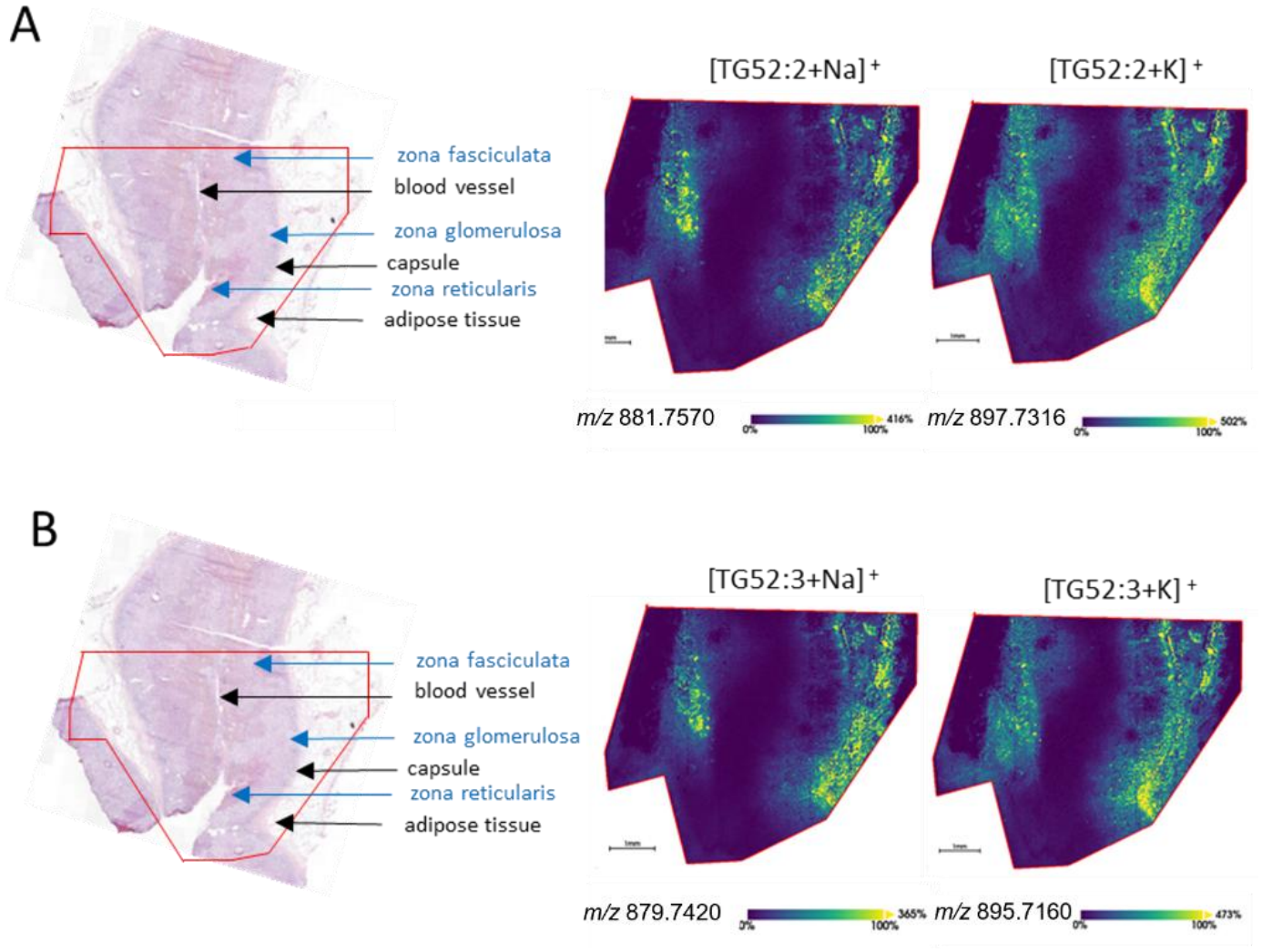
Normal adrenal section (sample 1) colored with hematoxylin-eosin (HE). The region analyzed in MALDI-FT-ICR on a consecutive section has been outlined in red. MALDI-FT-ICR imaging in positive mode on a consecutive section after in situ-derivatization with Girard T reagent followed by CHCA matrix deposition. TGs were detected under two different forms as sodium adduct [M+Na]^+^ and potassium adduct [M+K]^+^. A. TG 52:2. B. TG 52:3. Scale bar correspond to 1 mm.

**Figure 5.**
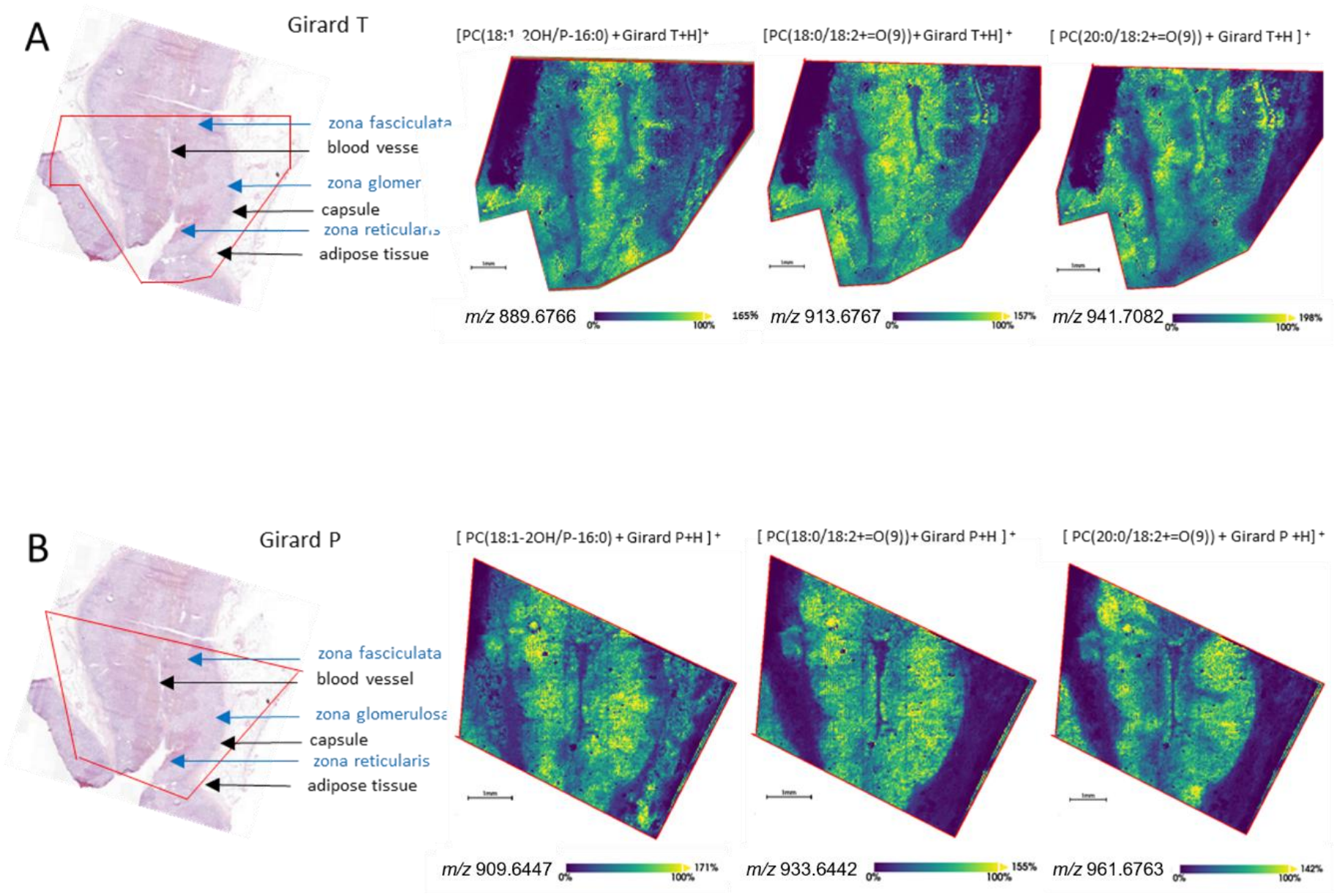
A. Normal adrenal section (sample 1) colored with hematoxylin-eosin (HE). The region analyzed in MALDI-FT-ICR on a consecutive section derivatized with Girard T reagent has been outlined in red. MALDI-FT-ICR imaging in positive mode on a normal adrenal section after *in situ*-derivatization with Girard reagent followed by CHCA matrix deposition. OxPC, PC (18:1-2OH/P-16:0), PC(18:0/18:2+=O(9) and PC(20:0/18:2+=O(9)), from left to right were only detected under their Girard reagent - derivatized form. A. Girard T-derivatization. B. Girard P-derivatization. Scale bar correspond to 1 mm.

Selected lipid ion images showed spatial contrast concordant with major histological regions in the sections examined. These distributions provided complementary anatomical landmarks for comparison with steroid images. Histology remained the basis for cortical-zone assignment.

### Steroids annotation in normal human adrenal cortex

Underivatized sections did not show any detection of steroid species, neither precursors (pregnenolone, progesterone, 17-hydroxypregnenolone, 17-hydroxyprogesterone) nor end products (cortisol and the two isomers corticosterone and 11-deoxycortisol isomers) nor androgens (androstenedione, dehydroepiandrosterone (DHEA), 11-hydroxyandrostenedione). This lack of signal is consistent with the intrinsically poor desorption/ionization of underivatized steroids and their strong ion suppression in complex lipid backgrounds (Figure S2).

By contrast, on-tissue derivatization with Girard T (Table 1) or Girard P conducts to a permanent positive charge on carbonyl groups, markedly enhancing ionization efficiency and enabling robust detection and spatial localization of steroid pathways including the detection of 10 molecular-formula features compatible with mono-Girard derivatives of adrenal steroid isomers (Table 1, Figure 6A-B).

**Figure 6.**
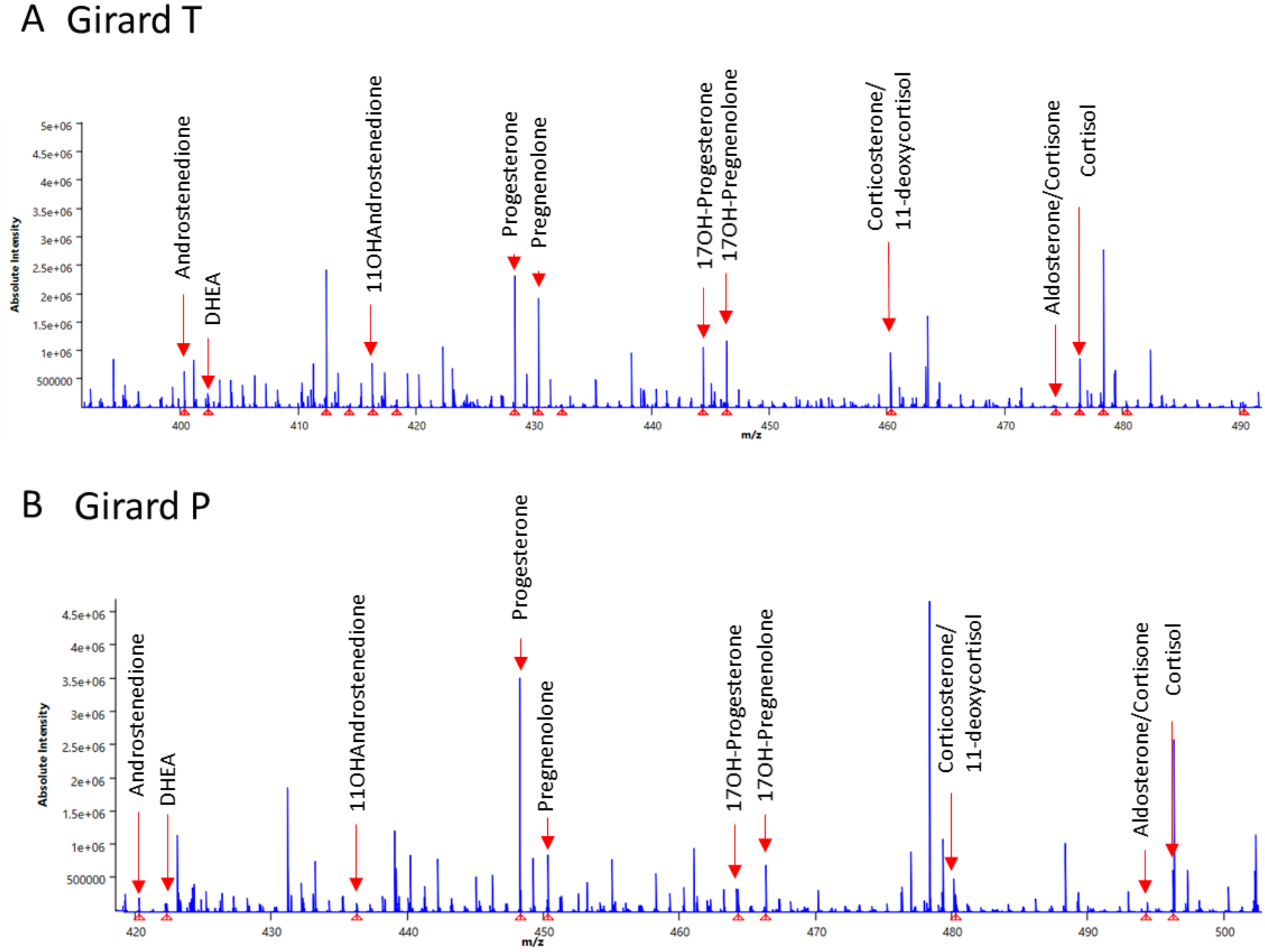
Mass spectrum obtained using MALDI-FT-ICR in positive mode on a normal adrenal section after in situ-derivatization with Girard T (A) or Girard P (B) reagent followed by CHCA matrix deposition. Ten different steroids or steroid isomers could be detected. Steroid names indicate the proposed predominant contributors to the corresponding molecular-formula signals, based on adrenal steroid biology and published tissue concentrations. These signals may include contributions from unresolved isomers, as listed in Table 1; the annotations do not imply isomer-specific identification.

**Table 1.**
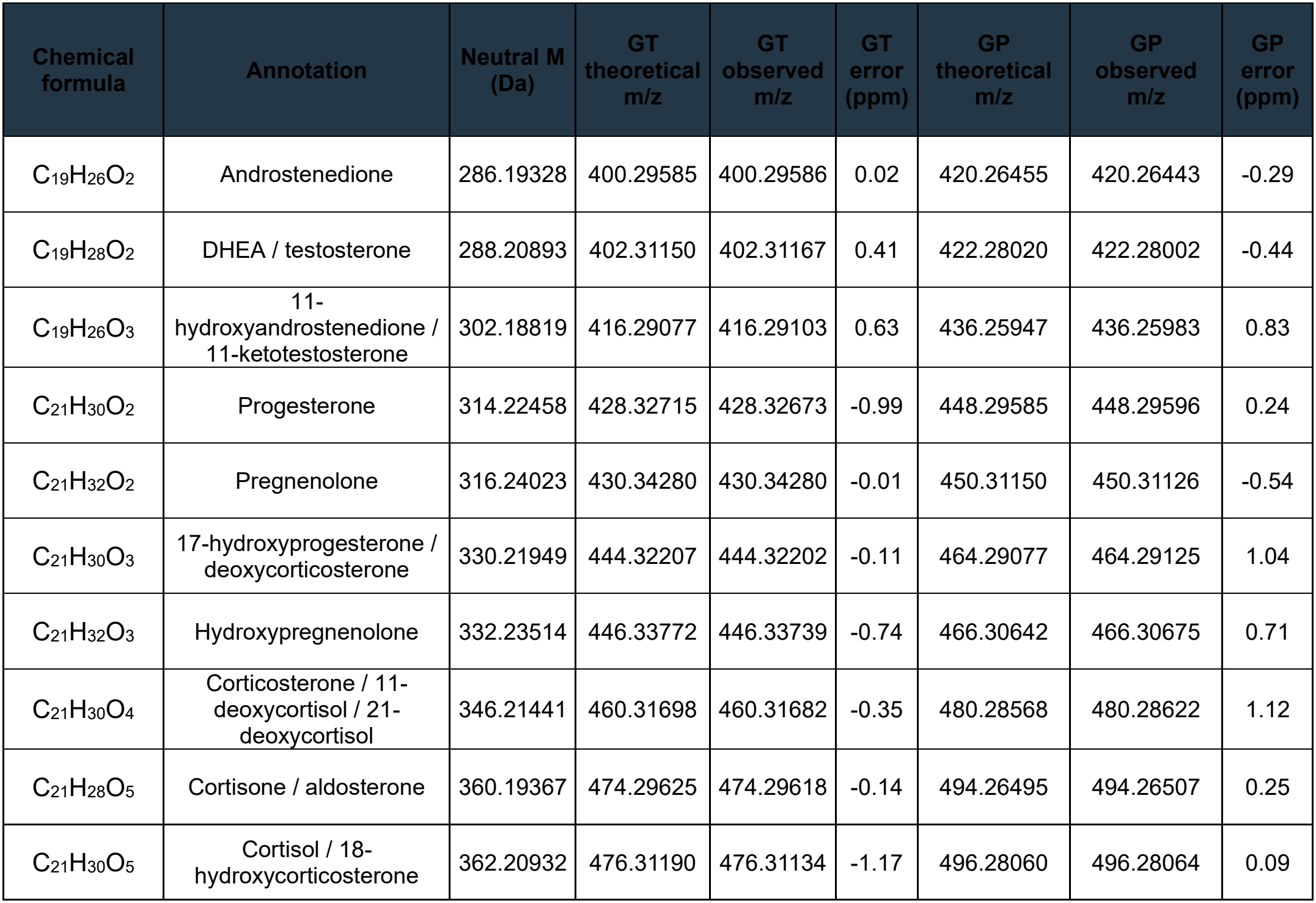
Steroids annotation from the MS data in Figure 6A.

Girard T and Girard P produced different signal patterns under the conditions examined. A signal near *m/z* 476.3114 interfered with the cortisol-compatible Girard T derivative (theoretical *m/z* 476.3119). Girard P shifted the derivative to theoretical *m/z* 496.2806, away from this interference (Figure S3). This shift improved analytical specificity relative to the interfering signal. Signal intensities on independently prepared sections do not establish an intrinsic sensitivity ranking between reagents.

Annotation was performed based on exact mass measurement for chemical formula determination and on *in situ* MS/MS to confirm the derivatization for the most intense steroids (androstenedione, progesterone, pregnenolone, 17OH-progesterone, 17OH-pregnenolone, C21H30O4 isomers and cortisol). In fact, Girard T derivatized steroid led to the characteristic loss of C3H9N (59.0735 Da) (Figure S5). Several steroid features could not be resolved from constitutional isomers that are also present in the adrenal cortex. Nevertheless, quantitative measurements from the two most comprehensive studies of intra-tissue steroid levels in normal adrenal cortex indicate that the dominant member of a given isomeric set typically exceeds the others by ≥6-fold ^11,12^). These published tissue concentration ratios support the predominant contribution of specific isomers and provide a basis for prioritizing the assignments discussed below. However, their relative contributions to the observed MALDI signals cannot be directly inferred without accounting for potential differences in derivatization yield and ionization response. For example, cortisol (C21H30O5) dominates over its isomer 18-hydroxycorticosterone by ∼18.6-fold; 17-hydroxyprogesterone (C21H30O3) exceeds 16-hydroxyprogesterone and 11-deoxycorticosterone by ∼6-16-fold; 11-hydroxyandrostenedione (C19H26O3) is ∼351-fold more abundant than its isomer 11-ketotestosterone; and DHEA (C19H28O2) concentration surpasses testosterone by ∼17.5-fold. A noticeable exception involves the C21H30O4 isomers—corticosterone, 11-deoxycortisol, and 21-deoxycortisol—where 21-deoxycortisol is negligible (≈12-55× lower than the others), but corticosterone is only ∼4.6–5.1× higher than 11-deoxycortisol, making contribution to the observed signal likely. This isomeric limitation of MALDI-FT-ICR could be mitigated by on-tissue MS/MS imaging as demonstrated by Takeo *et al*. ^13^ Nevertheless, our FT-ICR instrument does not support rapid, multiplexed MS/MS imaging meaning that multiple MS/MS acquisitions cannot be executed within a single run. Consequently, each targeted MS/MS image must be acquired on a separate serial section with a highly time-consuming workflow.

Comparison of MALDI-FT-ICR signals against previously reported intra-tissue steroid concentrations (nmol kg^-1^) in normal adrenal glands provides a contextual comparison for interpreting the observed steroid detectability. Cortisone, with a reported median concentration of 527 nmol kg^-1 12^, was among the lower-abundance steroid candidates detectable under our acquisition conditions. Steroids with reported median intra-tissue levels ≥ ∼1,000 nmol kg^-^¹ yielded reproducible, analyzable signals. Accordingly, lower-abundance species such as aldosterone, the terminal product of the mineralocorticoid pathway and an isomer of cortisone (C21H28O5), were not detected.

#### Spatial distribution of steroids in the adrenal cortex

In Girard T-derivatized normal adrenal sections, Δ5 precursors, pregnenolone and 17-hydroxypregnenolone, and the androgen DHEA were enriched in the innermost cortical layer, consistent with predominant localization in the ZR, established as the androgen-producing layer. Intermediate precursors (progesterone and 17-hydroxyprogesterone) extended beyond ZR into the ZF, established as the cortisol-producing layer, and revealing a clear ZR to ZF gradient. Along the androgen axis, androstenedione also localized primarily to ZR. By contrast, distal corticosteroid species, the isomeric pair corticosterone/11-deoxycortisol, and the final bioactive product cortisol exhibited broader distributions centered in ZF (Figure 7). Adjacent Girard P-treated sections showed qualitatively similar spatial patterns (Figure S6), supporting concordance across preparations within this specimen.

**Figure 7.**
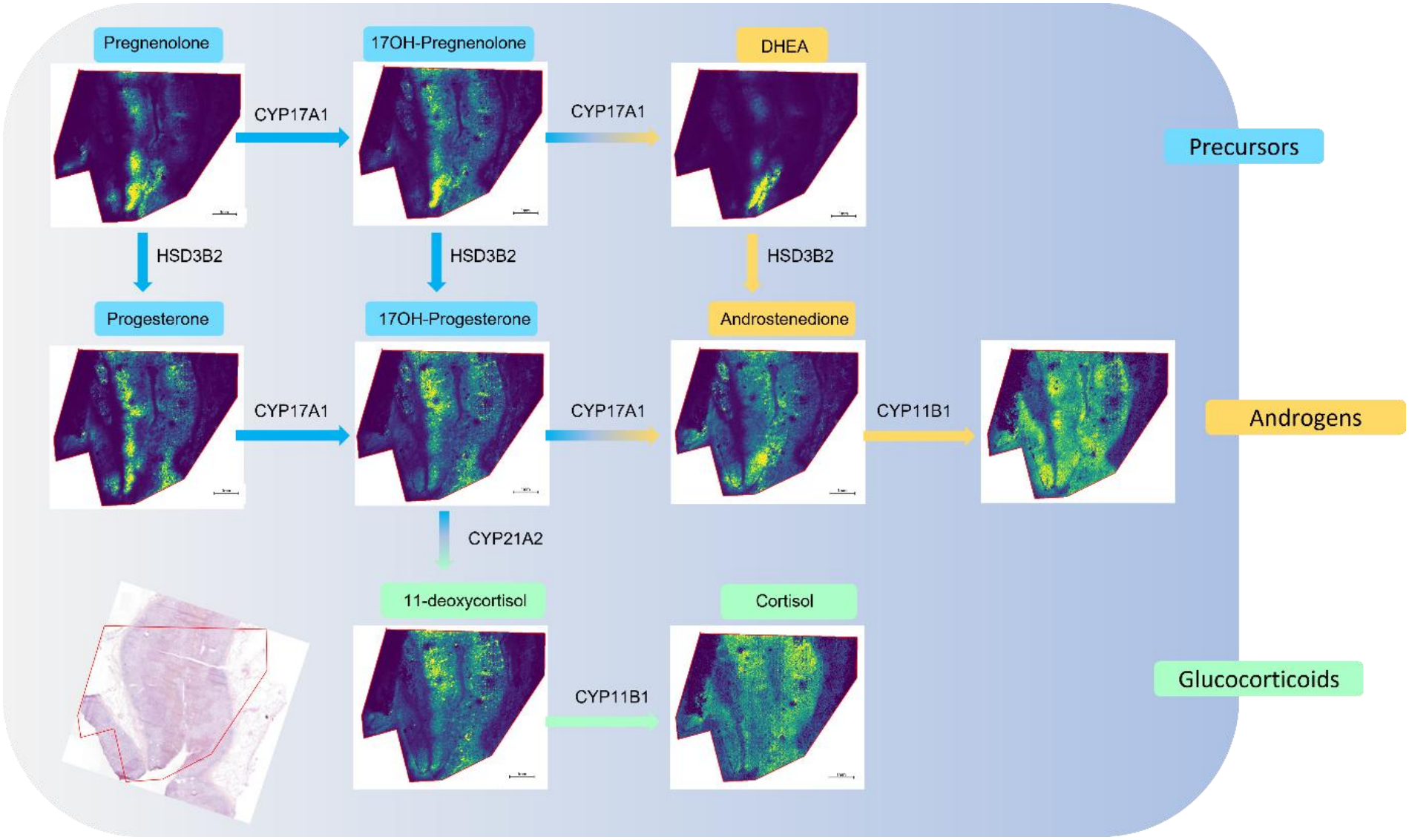
MALDI-FT-ICR imaging of steroids detected under their Girard T-derivatized form on a normal adrenal section. Steroid names indicate the proposed predominant contributors to the corresponding molecular-formula signals, based on adrenal steroid biology and published tissue concentrations. These signals may include contributions from unresolved isomers, as listed in Table 1; the annotations do not imply isomer-specific identification.

#### Pheochromocytoma as a negative control

Pheochromocytomas arise from adrenal medullary chromaffin cells rather than steroidogenic cortical cells. In the specimen examined, the targeted steroid-compatible signals were not detectable in the tumor region at the limit of detection of the MSI experiments but were detected in the adjacent cortex on the same section (Figure S7). This comparison supports cortical enrichment under shared preparation conditions.

### Tissue segmentation

Automatic tissue segmentation using k-means algorithm based on all the lipid and steroid annotated features allowed the identification of 5 functional zona reflecting the anatomical structures identifiable on the section colored with hematoxylin-eosin: in blue, the zona free from tissue; in green the adrenocortical tissue with in dark green the adrenal capsule and the zona glomerulosa and in light green the zona fasciculata and the zona reticularis; in pink the periadrenal adipose tissue and in orange some peri-tissular regions corresponding to the OCT embedding (Figure 8).

**Figure 8.**
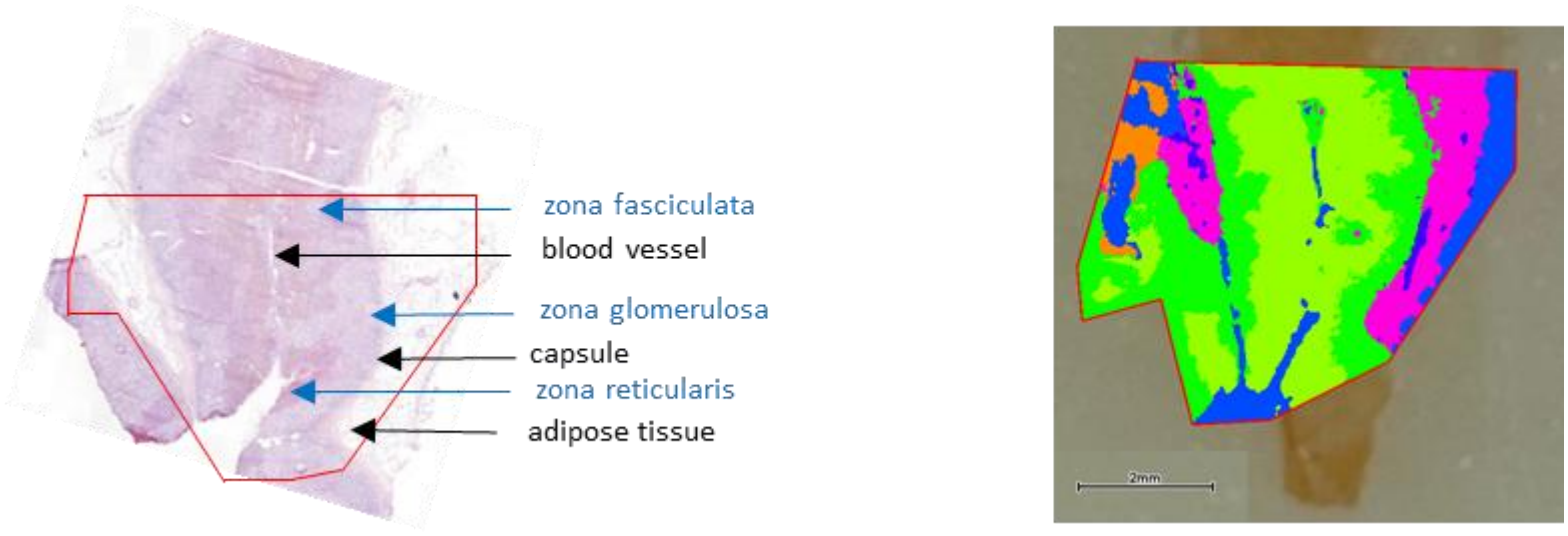
Automatic tissue segmentation using k-means algorithm identified 5 functional zona reflecting anatomical structures: in blue, the zona free from tissue; in green the adrenocortical tissue with in dark green the adrenal capsule and the zona glomerulosa and in light green the zona fasciculata and the zona reticularis; in pink the periadrenal adipose tissue and in orange some peri-tissular regions which might correspond to OCT embedding.

Restriction of Δ5 steroids, precursors (pregnenolone, 17-hydroxypregnenolone) and the androgen DHEA, to the innermost cortical layer (ZR) is consistent with the low HSD3B2 expression level in this zone (Human Protein Atlas, Tissue expression of HSD3B2 - Staining in adrenal gland - The Human Protein Atlas). By contrast, CYP17A1, CYP21A2, and CYP11B1 display broader cortical expression, aligning with the ZR to ZF spread of intermediate steroids (17-hydroxyprogesterone and the corticosterone/11-deoxycortisol isomers) and with intense cortisol detection throughout the zona fasciculata.

In the zona reticularis, high expression of cytochrome b5 (CYB5A), which enhances CYP17A1 17,20-lyase activity, together with low HSD3B2 expression, favors the Δ5 pathway toward DHEA production ^22^. Conversely, the steroidogenic enzyme profile of the zona fasciculata favors conversion of Δ5 precursors into Δ4 intermediates and subsequently glucocorticoids, providing a plausible explanation for their contrasting spatial distributions ^23^. These distributions may therefore reflect differences in both local steroid synthesis and subsequent utilization, rather than requiring a precursor and its downstream products to accumulate within the same cortical region.

## Conclusions and perspectives

In situ derivatization with Girard T and Girard P reagents combined with MALDI-FT-ICR MSI enabled spatial mapping of steroid precursors, corticosteroids and androgen-related metabolites in histologically non-neoplastic human adrenal cortex. Features attributed predominantly to Δ5 precursors and DHEA were enriched in the zona reticularis, whereas progesterone-related intermediates and corticosteroids exhibited broader distributions extending into the zona fasciculata. These patterns were consistent with established adrenal steroidogenic zonation. Complementary lipid images provided anatomical landmarks concordant with H&E staining, facilitating interpretation of the steroid distributions. This study examined histologically non-neoplastic adrenal cortex from only two donors undergoing adrenalectomy for a pheochromocytoma or an aldosterone-producing adenoma. The small, clinically selected sample set limits generalization of the observed distributions, which require confirmation in a larger cohort encompassing interindividual variability.

Sensitivity against reported intra-tissue concentrations indicated a practical detection threshold near ∼1 µmol kg⁻¹, consistent with non-detection of lower-abundance aldosterone. While Girard P produced lower signal than Girard T, it resolved a critical isobaric interference for cortisol and yielded concordant zonation on consecutive sections. These exploratory findings provide a basis for further evaluation of the workflow in larger cohorts and for investigating altered steroid distributions in adrenocortical tumors.

Limitations include MS/MS throughput on FT-ICR and incomplete isomer resolution. To overcome the ineffectiveness separation of isomeric species using only HRMS measurements, MALDI coupled to ion mobility – mass spectrometry (IM-MS), potentially augmented by MALDI-2, should be tested to differentiate isomers directly form the tissue surface. Nevertheless, it has been demonstrated that lithium adducts are necessary to distinguish isomers such as corticosterone from 11-deoxycortisol using LC-IM-MS ^21^. The transposition to MALDI-IM-MS imaging still requires long-time consuming sample preparation and a dedicated instrument not available for our study.

## Supporting information

SuppInfo

## Acknowledgments

Financial support from the IR INFRANALYTICS FR2054 for conducting the research is gratefully acknowledged. Medical fellow grant from E4H Engineering for Health / IP Institut Polytechnique Paris is widely acknowledged. Financial support from the INCA-DGOS Programme de recherche translationnelle en cancérologie Comete-Care PRT-K 2021-027 and APHP DRCI for the tissue collection is greatly acknowledged. HISTIM platform is also gratefully acknowledged for the preparation of tissue sections

## Supporting information

Supporting information: lipid feature annotations and mass errors; steroid biosynthesis scheme; underivatized ion images; on-tissue tandem mass spectra; additional steroid and lipid images; and exploratory tissue segmentation.

