## Supplementary material for "Deciphering the distribution of steroids in human adrenocortical tissues using on-tissue derivatization and MALDI-FT-ICR imaging": SuppInfo

**Table S1.** Adrenal tissue imaging of steroid hormones and related sterols

**Table S2.** Lipids annotation from the MS data in Figure 1.

**Figure S1.** Biosynthetic pathway of steroids. Adrenal steroidogenesis relies on a cascade of enzymatic reactions taking cholesterol as initial substrate and leads to the synthesis of bioactive steroids (aldosterone in mineralocorticoid pathway, cortisol in glucocorticoid pathway, testosterone in androgen pathway). Oxo-androgens come from the action of CYP11B1 on classical androgens androstenedione and testosterone, leading to the synthesis of a new bioactive androgen ketotestosterone after a last enzymatic step catalyzed by HSD11B2, preferentially expressed in peripheric tissue. Mineralocorticoids, glucocorticoids and classical androgens are schematically reported to be produced in zona glomerulosa, zona fasciculata and zona reticularis, respectively. However, the localization of oxo-androgens has not been elucidated yet.

**Figure S2.** MALDI-FT-ICR imaging of cortisol on adrenal tissue samples after CHCA matrix deposition. No signal could be detected either on protonated or sodium adduct forms.

**Figure S3.** MALDI-FT-ICR imaging of cortisol on normal adrenal tissue sample. Cortisol detection after Girard T derivatization was altered by an interferent ion. This analytical interference was solved using Girard P derivatization.

**Figure S4.** *In situ* MS/MS confirmed the chemical structure of PC(18:1(12Z)-2OH(9,10)/P-16:0) and PC(20:0/18:2+=O(9)) with the typical fragment at *m/z* 184.

**Figure S5.** In situ MS/MS confirmed the proper derivatization of steroid molecules with Girard T reagent with the typical neutral loss 59.073 uma.

**Figure S6.** Girard P-derivatized steroid images from the second adrenal specimen (sample 2). .

**Figure S7.** MALDI-FT-ICR imaging of steroids on a pheochromocytoma tissue sample (sample 3) after Girard P derivatization and CHCA matrix deposition. Pheochromocytoma tissue yielded no detectable steroid ions, whereas the adjacent normal adrenal cortex on the same section displayed the expected steroid signals

Girard P-derivatized steroid images from the second adrenal specimen (sample 2).

| Study | Biological material | MS imaging | Reagent and matrix | Coverage | Steroids |
| --- | --- | --- | --- | --- | --- |
| Cobice et al. 2013 (1) | Rat; male Sprague–Dawley; adrenal cryosections, n = 6 | MALDI-FT-ICR | Girard T | 2 | Corticosterone; 11-dehydrocorticosterone |
| Sun et al. 2018 (2) | Human adult adrenal; non-neoplastic tissue | MALDI-FT-ICR | No derivatization; 9-aminoacridine | 2 steroids + 1 sterol | DHEA sulfate; pregnenolone sulfate; cholesterol sulfate |
| Sugiura et al. 2018 (3) | Rat adrenal; low-sodium and normal-salt diets; n = 3/group | MALDI-FT-ICR | Girard T | 4 | Aldosterone; 18-hydroxycorticosterone; progesterone; corticosterone |
| Sugiura et al. 2018 (3) | Human; 8 primary-aldosteronism cases | MALDI-FT-ICR | Girard T | 5 | Aldosterone and cortisone (resolved by tandem MSI); cortisol/18-hydroxycorticosterone; progesterone; 18-hydroxycortisol; 18-oxocortisol |
| Takeo et al. 2019 (4) | Human adrenal;; rat tissue | MALDI-LTQ XL; $MS^3$ | Girard T | 4 | Cortisol; cortisone; aldosterone; 18-hydroxycortisol |
| Murakami et al. 2019 (5) | Human APA; 136 patients; FFPE tissue microarrays | MALDI-FT-ICR | No derivatization; 9-aminoacridine | 2 | 18-Hydroxycortisol; 18-oxocortisol |
| Karashima and Osaka 2022 (6) | Ferret adrenal | Pt-film SALDI | No derivatization; Pt film | 1 | Pregnenolone |
| Murakami et al. 2023 (7) | Human; 35 cortisol-producing and 11 nonfunctioning adenomas; FFPE | MALDI-TOF/TOF | No derivatization; 9-aminoacridine | 6 steroids + 1 sterol | C19H28O2 androgen group; C19H28O5S androgen-sulfate group; 3α-hydroxy-5β-pregnan-20-one; pregnenolone sulfate; 18-hydroxycortisol; estradiol-sulfate annotation; plus cholesterol sulfate |
| Lodén et al. 2024 (8) | Rat; male Sprague–Dawley adrenal cortex | MALDI-FT-ICR | Reactive hydrazide matrices; Girard P for comparison | 3 | Pregnenolone; pregnanolone; a 17-hydroxylated pregnane steroid |
| Takata et al. 2026 (9) | Pig; female adrenal; frozen sections | ME-SALDI-SpiralTOF; | Girard T; Pt film (~3 nm) | 5 | Progesterone; 16α-hydroxyprogesterone/11-deoxycorticosterone/17α-hydroxyprogesterone; corticosterone/11-deoxycortisol; aldosterone/cortisone; 18-hydroxycorticosterone/cortisol |
| Nagano et al. 2026 (10) | Human CPA/MACS, APA and nonfunctioning adenoma | MALDI ion-trap TOF (iMScope TRIO) | Girard T | 2 | 11-Deoxycortisol-d5 and cortisol-d5 |
| Present study | Human; histologically non-neoplastic cortex from 2 surgical adrenal glands | MALDI-FT-ICR, | Girard T<br>or Girard P | 10 | DHEA/testosterone; 11-hydroxyandrostenedione/11-ketotestosterone; progesterone; pregnenolone; 17-hydroxyprogesterone/11-deoxycorticosterone; 17-hydroxypregnenolone; corticosterone/11-deoxycortisol/21-deoxycortisol; cortisol/18-hydroxycorticosterone, cortisone/aldosterone, androstenedione |

**Table S1.** Adrenal tissue imaging of steroid hormones and related sterols


| **Annotation** | **Formula** | **Observed *m/z*** | **Theoretical *m/z*** | **Error (ppm)** |
| --- | --- | --- | --- | --- |

| | | | | |
| --- | --- | --- | --- | --- |
| $[\text{LPE O-19:2+H}]^+$ | C24H48NO6P | 478.32910 | 478.32920 | -0.21 |
| $[\text{LPC 16:0+H}]^+$ / $[\text{PC O-16:0+H}]^+$ | C24H50NO7P | 496.33990 | 496.33977 | 0.27 |
| $[\text{LPC O-18:2+H}]^+$ / $[\text{CerP 26:1;O2+H}]^+$ | C26H52NO6P | 506.36070 | 506.36050 | 0.39 |
| $[\text{FAHFA 37:3;O+H}]^+$ | C37H66O4 | 575.50360 | 575.50339 | 0.37 |
| $[\text{SM 34:1;O2+H}]^+$ | C39H79N2O6P | 703.57460 | 703.57485 | -0.36 |
| $[\text{PA 34:2+K}]^+$ | C37H69O8PK | 711.43600 | 711.43616 | -0.23 |
| $[\text{PA 34:1+K}]^+$ | C37H71O8PK | 713.45180 | 713.45181 | -0.02 |
| $[\text{PA 36:3+Na}]^+$ | C39H71O8PNa | 721.47740 | 721.47788 | -0.66 |
| $[\text{PA 36:2+Na}]^+$ | C39H73O8PNa | 723.49300 | 723.49353 | -0.73 |
| $[\text{SM 34:1;O2+Na}]^+$ | C39H79N2O6PNa | 725.55640 | 725.55680 | -0.55 |
| $[\text{PC 32:1+H}]^+$ | C40H78NO8P | 732.55360 | 732.55378 | -0.25 |
| $[\text{PC 32:0+H}]^+$ | C40H80NO8P | 734.56920 | 734.56943 | -0.32 |
| $[\text{PA 36:3+K}]^+$ | C39H71O8PK | 737.45150 | 737.45181 | -0.43 |
| $[\text{PA 36:2+K}]^+$ | C39H73O8PK | 739.46700 | 739.46746 | -0.63 |
| $[\text{SM 34:1;O2+K}]^+$ | C39H79N2O6PK | 741.53060 | 741.53073 | -0.18 |
| $[\text{PG O-32:1+K}]^+$ | C38H75O9PK | 745.47740 | 745.47803 | -0.84 |
| $[\text{PA 38:4+Na}]^+$ | C41H73O8PNa | 747.49310 | 747.49353 | -0.57 |
| $[\text{PG O-32:0+K}]^+$ | C38H77O9PK | 747.49310 | 747.49368 | -0.77 |
| $[\text{PA 38:3+Na}]^+$ | C41H75O8PNa | 749.50840 | 749.50918 | -1.04 |
| $[\text{CerP 42:2;O2+Na}]^+$ | C42H82NO6PNa | 750.57680 | 750.57720 | -0.53 |
| $[\text{SM 36:1;O2+Na}]^+$ | C41H83N2O6PNa | 753.58780 | 753.58810 | -0.39 |
| $[\text{PC 32:1+Na}]^+$ | C40H78NO8PNa | 754.53480 | 754.53573 | -1.23 |
| $[\text{PC 32:0+Na}]^+$ | C40H80NO8PNa | 756.55120 | 756.55138 | -0.23 |

| | | | | |
| --- | --- | --- | --- | --- |
| $[PC\ 34:2+H]^+$ | C42H80NO8P | 758.56842 | 758.56943 | -1.33 |
| $[PC\ 34:1+H]^+$ | C42H82NO8P | 760.58590 | 760.58508 | 1.08 |
| $[PA\ 38:5+K]^+$ | C41H71O8PK | 761.45200 | 761.45181 | 0.24 |
| $[PA\ 38:3+K]^+$ | C41H75O8PK | 765.48370 | 765.48311 | 0.77 |
| $[PA\ 38:2+K]^+$ | C41H77O8PK | 767.49900 | 767.49876 | 0.31 |
| $[PE\ O-38:7+Na]^+$ | C43H74NO7PNa | 770.50960 | 770.50951 | 0.11 |
| $[PC\ 32:0+K]^+$ | C40H80NO8PK | 772.52464 | 772.52531 | -0.87 |
| $[PE\ 38:1+H]^+$ | C43H84NO8P | 774.60120 | 774.60073 | 0.60 |
| $[PC\ 36:5+H]^+$ | C44H78NO8P | 780.55230 | 780.55378 | -1.90 |
| $[PC\ 34:2+Na]^+$ | C42H80NO8PNa | 780.55230 | 780.55138 | 1.18 |
| $[PC\ 34:1+Na]^+$ | C42H82NO8PNa | 782.56676 | 782.56703 | -0.34 |
| $[PC\ 36:2+H]^+$ | C44H84NO8P | 786.60120 | 786.60073 | 0.59 |
| $[PC\ 34:2+K]^+$ | C42H80NO8PK | 796.52610 | 796.52531 | 0.99 |
| $[PC\ 36:4+Na]^+$ | C44H80NO8PNa | 804.55100 | 804.55138 | -0.47 |
| $[PC\ 38:5+H]^+$ | C46H82NO8P | 808.58450 | 808.58508 | -0.72 |
| $[PC\ 38:4+H]^+$ | C46H84NO8P | 810.59998 | 810.60073 | -0.93 |
| $[SM\ 42:2;O2+H]^+$ | C47H93N2O6P | 813.68500 | 813.68440 | 0.73 |
| $[SM\ 42:1;O2+H]^+$ | C47H95N2O6P | 815.70040 | 815.70005 | 0.43 |
| $[PC\ 36:4+K]^+$ | C44H80NO8PK | 820.52052 | 820.52531 | -5.84 |
| $[PC\ 36:3+K]^+$ | C44H82NO8PK | 822.54100 | 822.54096 | 0.04 |
| $[PC\ 36:2+K]^+$ | C44H84NO8PK | 824.55730 | 824.55661 | 0.83 |
| $[PC\ 40:8+H]^+$ | C48H80NO8P | 830.56860 | 830.56943 | -1.00 |
| $[PC\ 38:4+Na]^+$ | C46H84NO8PNa | 832.58230 | 832.58268 | -0.45 |

| | | | | |
|---|---|---|---|---|
| $[SM\ 42:2;O2+Na]^+$ | C47H93N2O6PNa | 835.66706 | 835.66635 | 0.85 |
| $[SM\ 42:1;O2+Na]^+$ | C47H95N2O6PNa | 837.68410 | 837.68200 | 2.51 |
| $[PC\ 38:5+K]^+$ ou $[PE\ 41:5+K]^+$ | C46H82NO8PK | 846.54240 | 846.54096 | 1.70 |
| $[PC\ 38:4+K]^+$ | C46H84NO8PK | 848.55599 | 848.55661 | -0.73 |
| $[SM\ 42:2;O2+K]^+$ | C47H93N2O6PK | 851.64068 | 851.64028 | 0.47 |
| $[SM\ 42:1;O2+K]^+$ | C47H95N2O6PK | 853.65746 | 853.65593 | 1.79 |
| $[TG\ 52:3+H]^+$ | C55H100O6 | 857.75600 | 857.75927 | -3.81 |
| $[TG\ 52:3+Na]^+$ | C55H100O6Na | 879.74200 | 879.74121 | 0.90 |
| $[TG\ 52:2\ +Na]^+$ | C55H102O6Na | 881.75700 | 881.75686 | 0.16 |
| $[TG\ 52:3+K]^+$ | C55H100O6K | 895.71600 | 895.71515 | 0.95 |
| $[TG\ 52:2 + K]^+$ | C55H102O6K | 897.73163 | 897.73080 | 0.93 |
| $[PE\ 44:0+K]^+$ | C49H98NO8PK | 898.66530 | 898.66616 | -0.96 |
| $[PC\ 50:0+H]^+$ | C58H116NO8P | 986.84952 | 986.85113 | -1.63 |
| $[PS\ O-36:1+Girard\ T]^+$ | C42H82NO9P | 889.67660 | 889.67529 | 1.47 |
| $[PS\ O-36:0+Girard\ T]^+$ | C42H84NO9P | 891.68994 | 891.69094 | -1.13 |
| $[PS\ O-38:3+Girard\ T]^+$ | C44H82NO9P | 913.67670 | 913.67529 | 1.54 |
| $[PS\ O-38:1+Girard\ T]^+$ | C44H86NO9P | 917.70547 | 917.70659 | -1.22 |
| $[PC\ 38:4;O\ /\ PS\ O-40:4+Girard\ T]^+$ | C46H84NO9P | 939.69250 | 939.69094 | 1.66 |
| $[PS\ O-40:3+Girard\ T]^+$ | C46H86NO9P | 941.70818 | 941.70659 | 1.68 |

**Table S2.** Lipids annotation from the MS data in Figure 1.

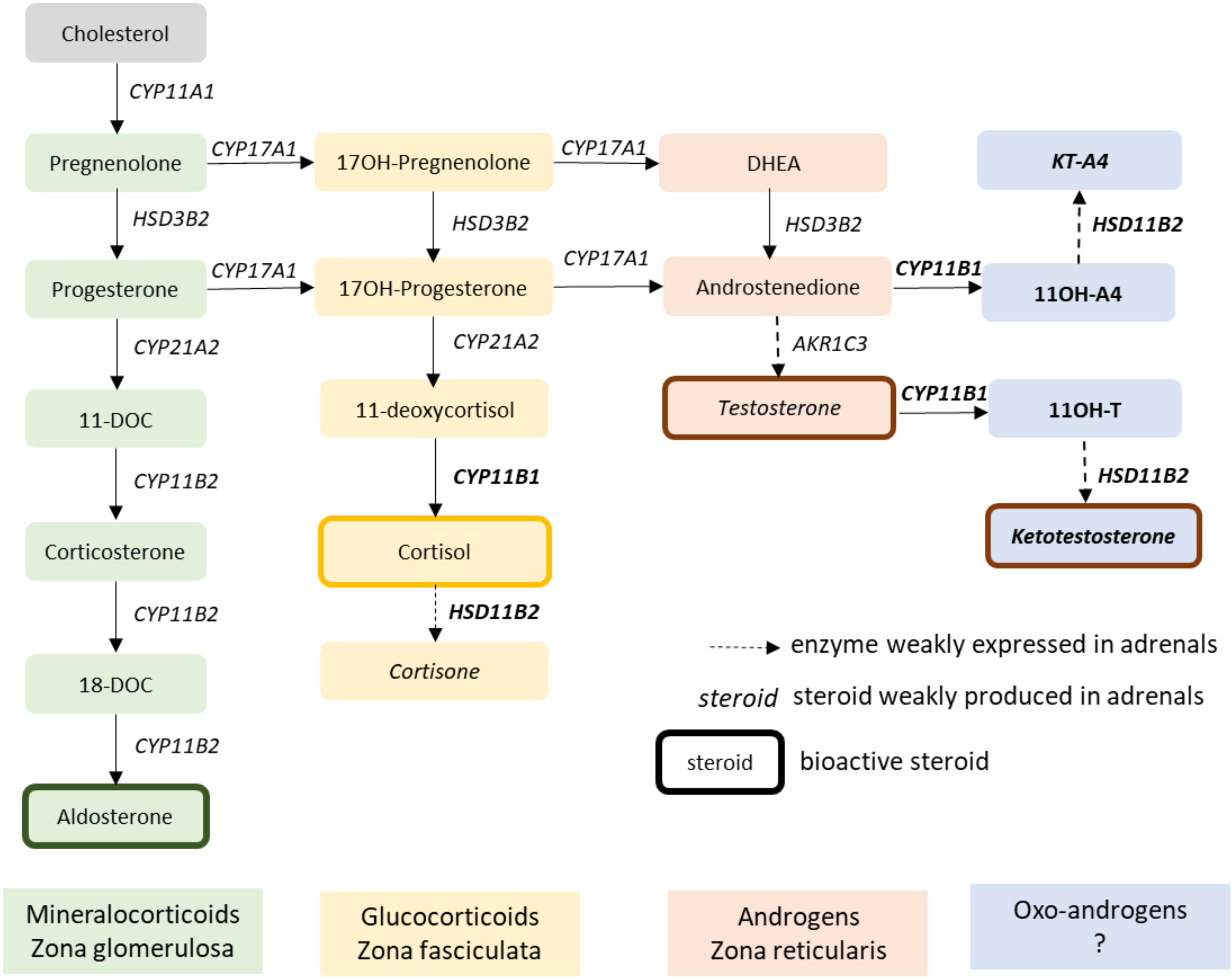



**Figure S1.** Adrenal steroidogenesis relies on a cascade of enzymatic reactions taking cholesterol as initial substrate and leads to the synthesis of bioactive steroids (aldosterone in mineralocorticoid pathway, cortisol in glucocorticoid pathway, testosterone in androgen pathway). Oxo-androgens come from the action of CYP11B1 on classical androgens androstenedione and testosterone, leading to the synthesis of a new bioactive androgen ketotestosterone after a last enzymatic step catalyzed by HSD11B2, preferentially expressed in peripheric tissue. Mineralocorticoids, glucocorticoids and classical androgens are schematically reported to be produced in zona glomerulosa, zona fasciculata and zona reticularis, respectively. However, the localization of oxo-androgens has not been elucidated yet.

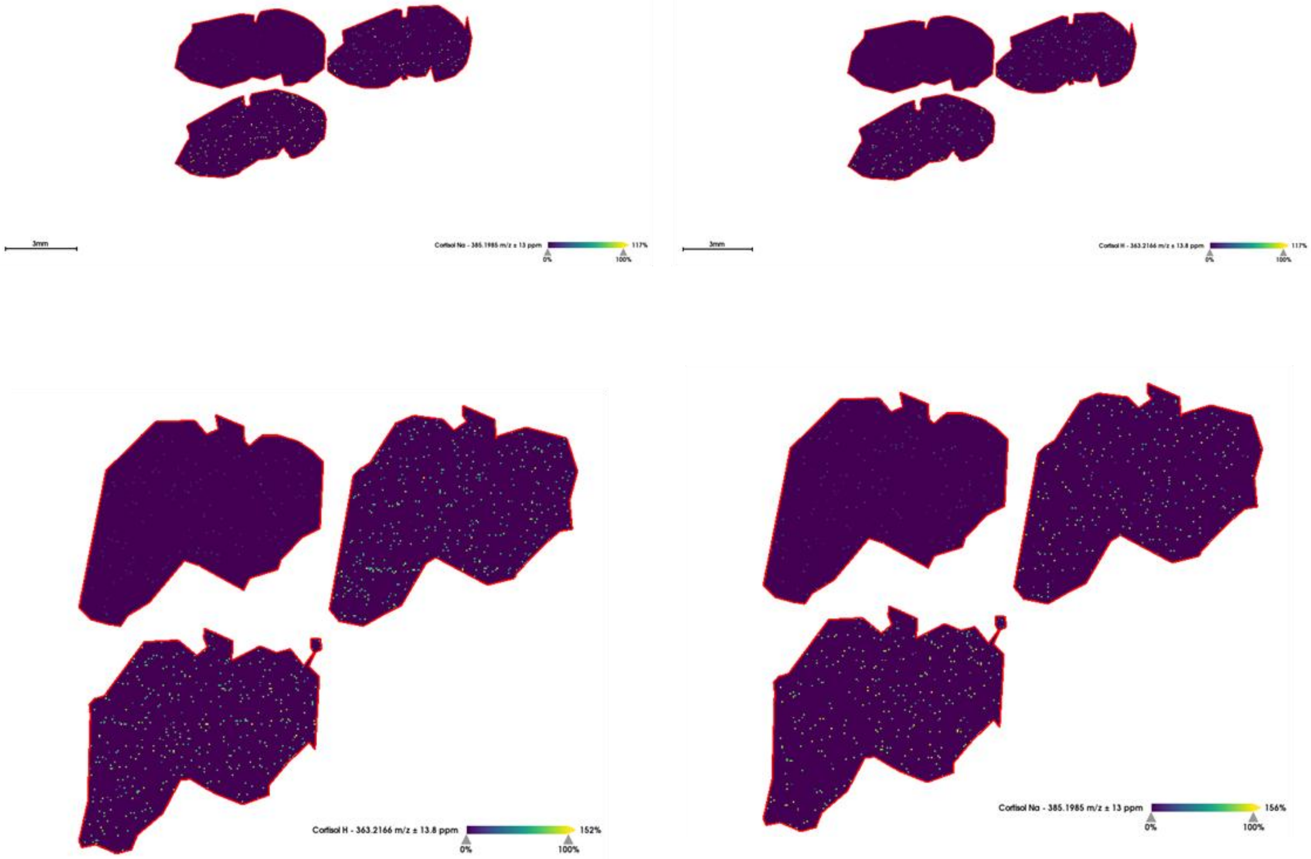


**Figure S2.** MALDI-FT-ICR imaging of cortisol on adrenal tissue samples after CHCA matrix deposition. No signal could be detected either on protonated or sodium adduct forms.

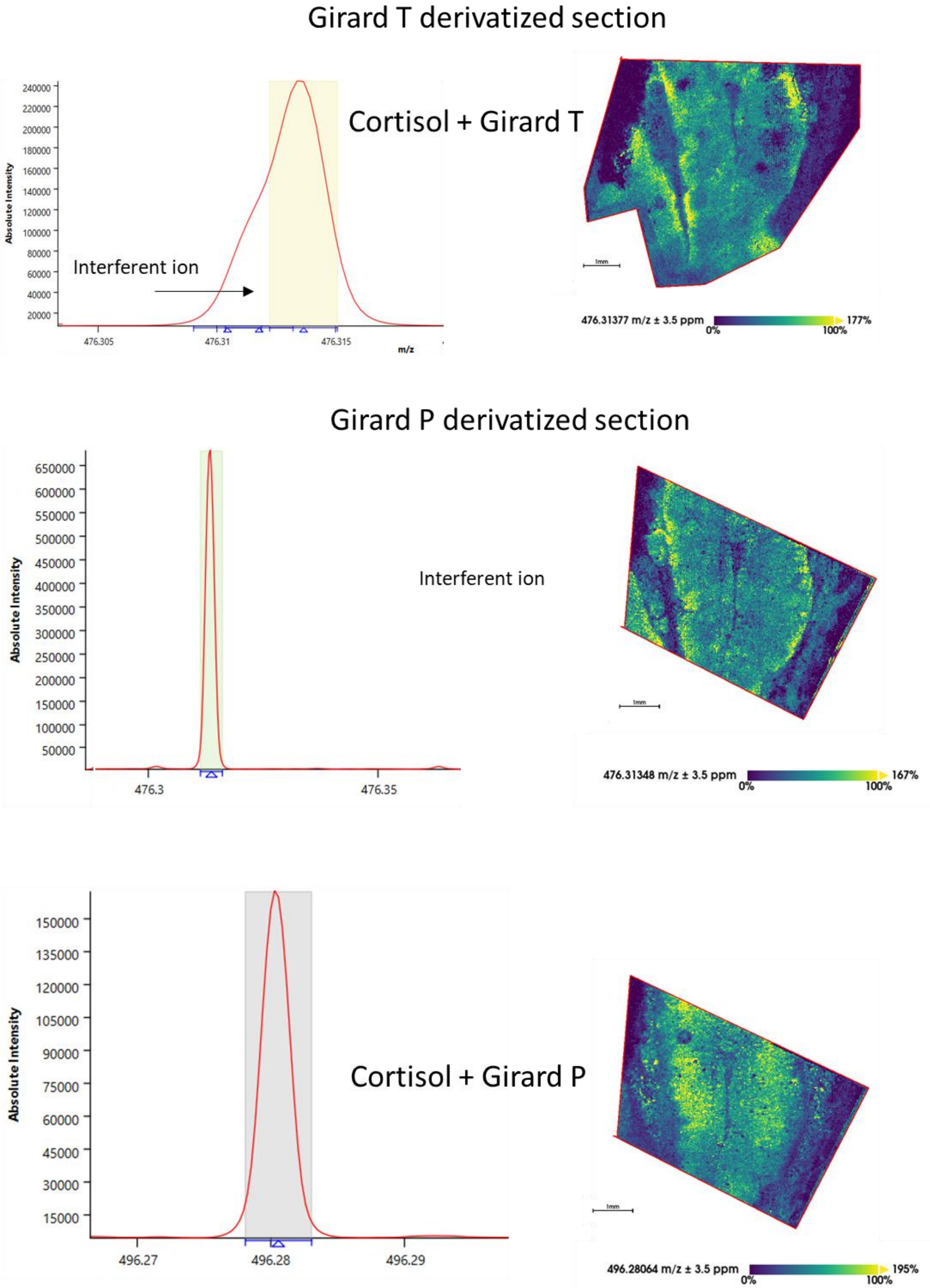



**Figure S3.** MALDI-FT-ICR imaging of cortisol on normal adrenal tissue sample. Cortisol detection after Girard T derivatization was altered by an interferent ion. This analytical interference was solved using Girard P derivatization.

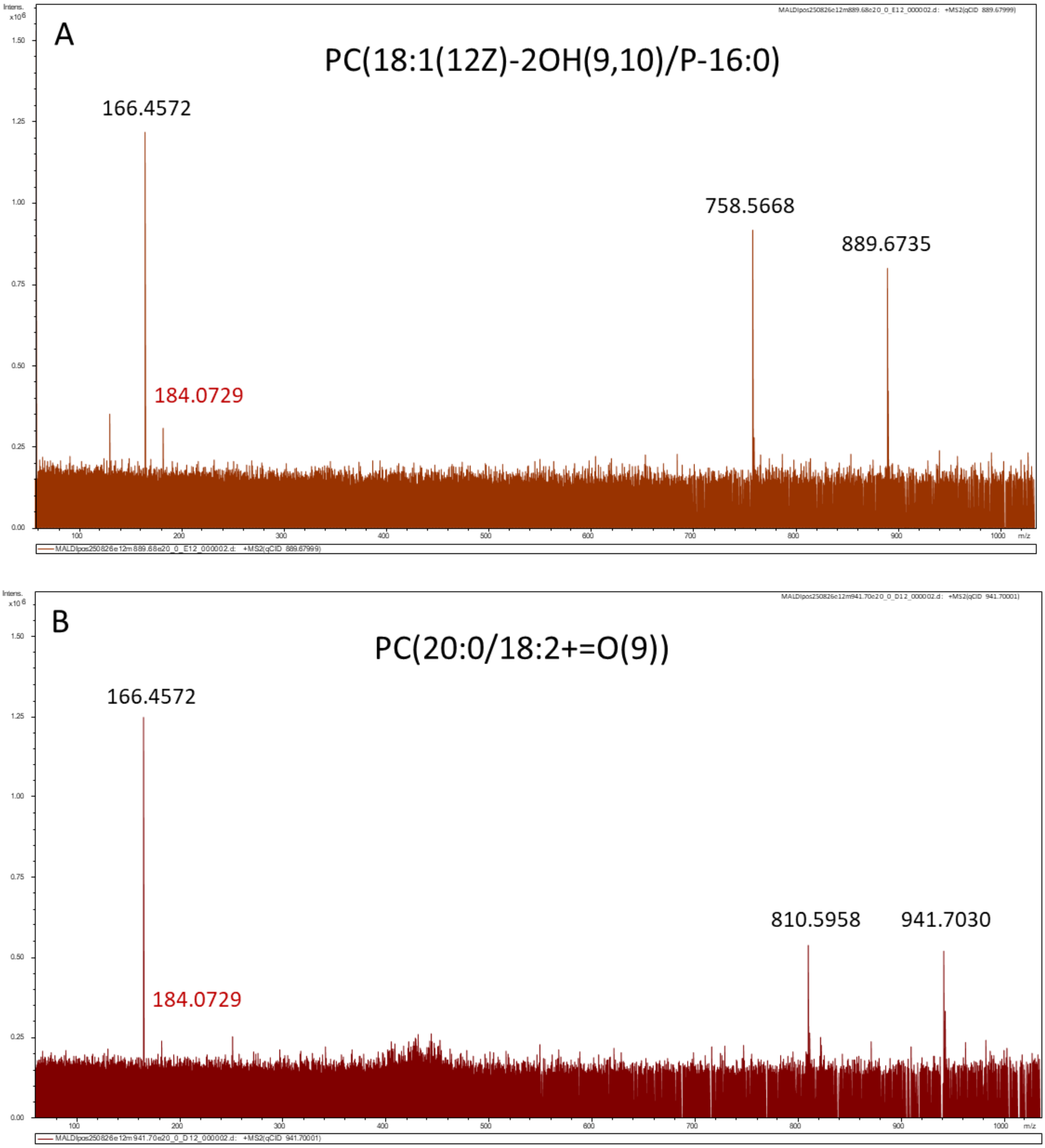


**Figure S4.** *In situ* MS/MS confirmed the chemical structure of PC(18:1(12Z)-2OH(9,10)/P-16:0) and PC(20:0/18:2+=O(9)) with the typical fragment at *m/z* 184.

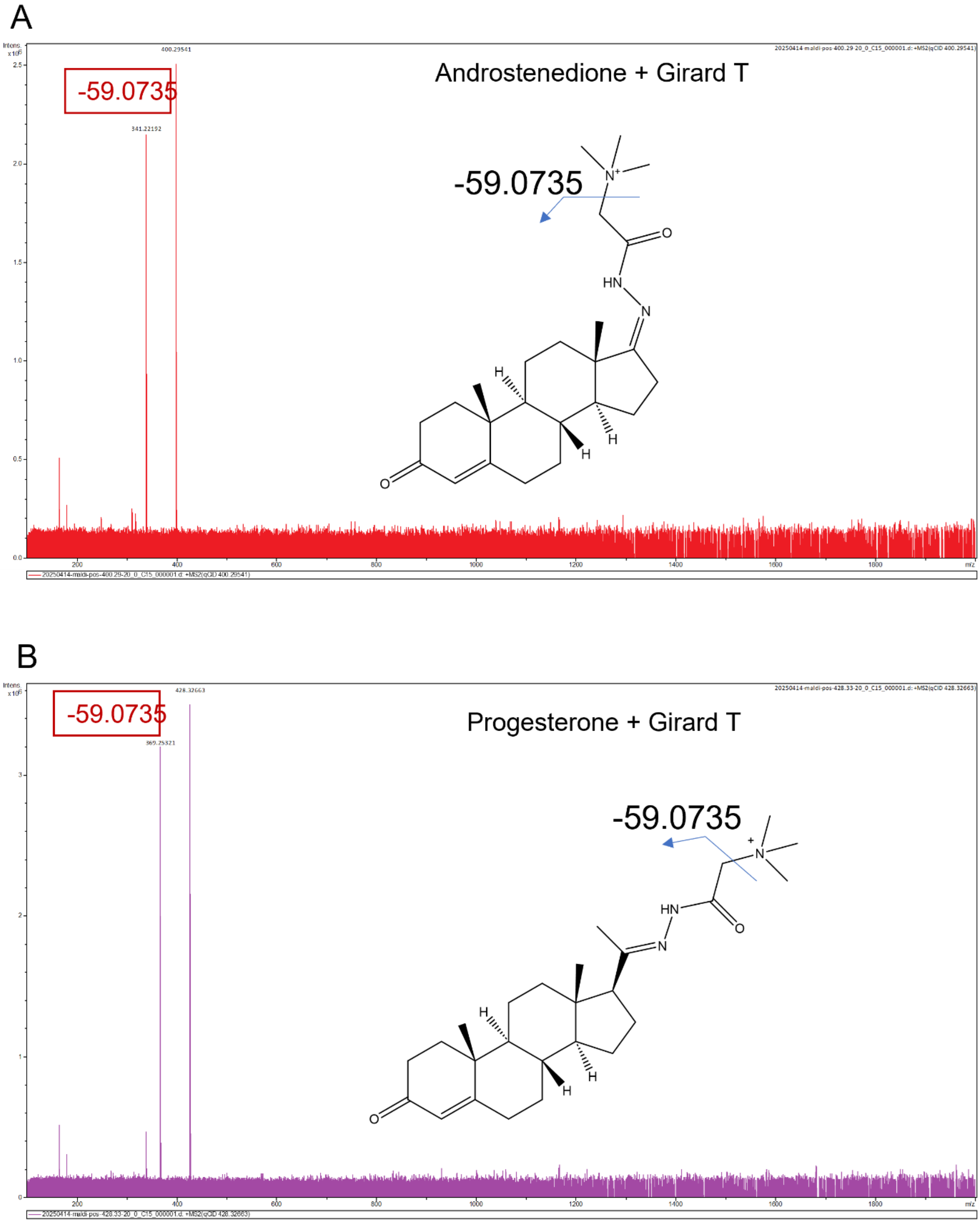

A
Intens.
x $10^6$
2.5
2.0
1.5
1.0
0.5
0.0
20250414-maldi-pos-400.29-20_0_C15_000001.d: +MS2(qCID 400.29541)
Androstenedione + Girard T
-59.0735
400.29541
341.22192
-59.0735
$N^+$
O
HN
N
H
H
H
O
200
400
600
800
1000
1200
1400
1600
1800
m/z
20250414-maldi-pos-400.29-20_0_C15_000001.d: +MS2(qCID 400.29541)
B
Intens.
x $10^6$
3
2
1
0
20250414-maldi-pos-428.33-20_0_C15_000001.d: +MS2(qCID 428.32663)
Progesterone + Girard T
-59.0735
428.32663
369.25321
-59.0735
$N^+$
HN
O
N
H
H
H
O
200
400
600
800
1000
1200
1400
1600
1800
m/z
20250414-maldi-pos-428.33-20_0_C15_000001.d: +MS2(qCID 428.32663)

C

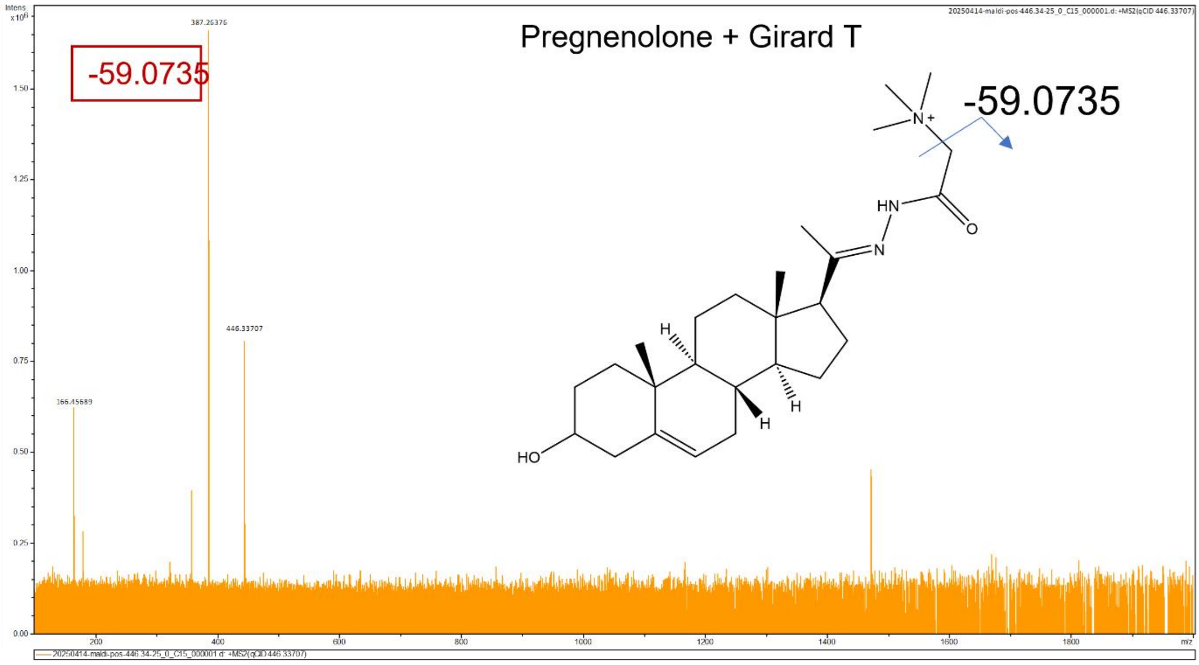

Intens.
$\times 10^6$
1.50
1.25
1.00
0.75
0.50
0.25
0.00
20250414-maldi-pos-446.34-25_0_C15_000001.d: +MS2(qCID 446.33707)
Pregnenolone + Girard T
-59.0735
387.26376
446.33707
166.45689
-59.0735
N +
HN
O
N
H
H
H
HO
200
400
600
800
1000
1200
1400
1600
1800
m/z
20250414-maldi-pos-446.34-25_0_C15_000001.d: +MS2(qCID 446.33707)


D

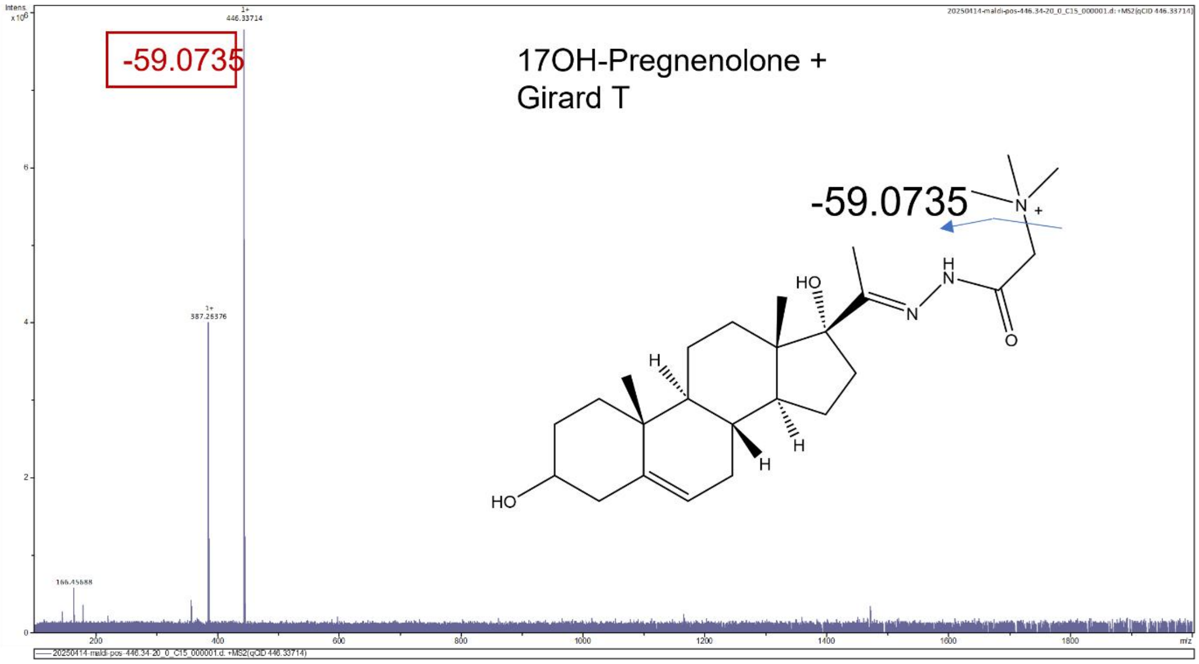

Intens.
$\times 10^6$
6
4
2
0
20250414-maldi-pos-446.34-20_0_C15_000001.d: +MS2(qCID 446.33714)
17OH-Pregnenolone + Girard T
-59.0735
1+
446.33714
1+
387.26376
166.45688
-59.0735
N +
H
N
O
N
HO
H
H
H
HO
200
400
600
800
1000
1200
1400
1600
1800
m/z
20250414-maldi-pos-446.34-20_0_C15_000001.d: +MS2(qCID 446.33714)

E

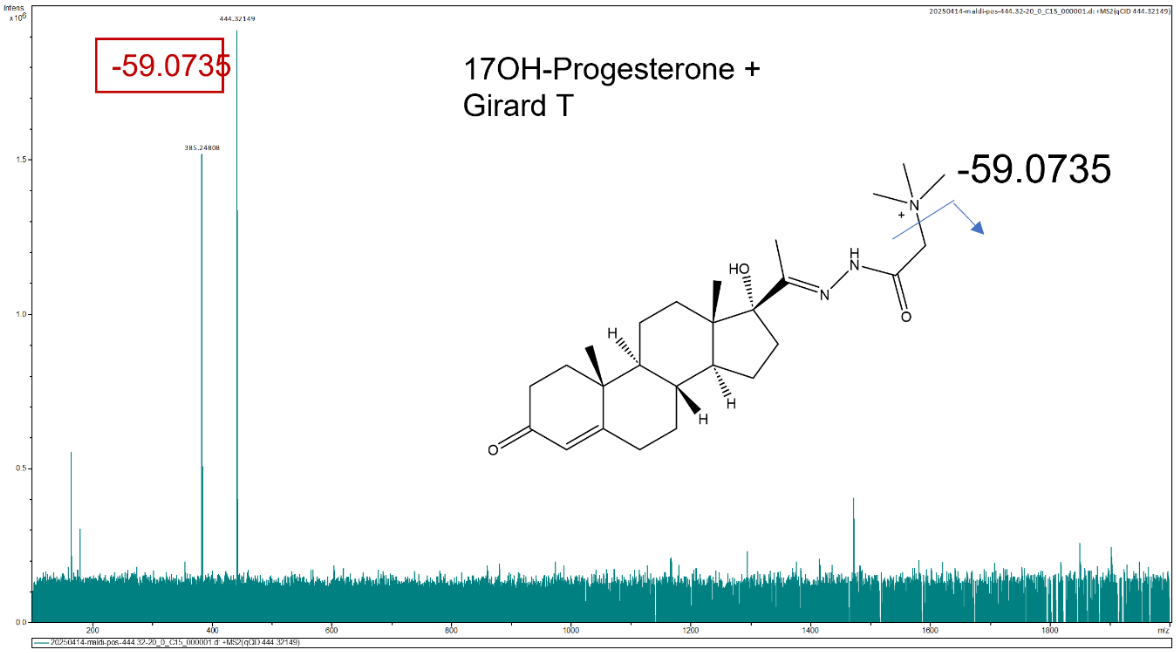

Intens.
$x10^6$
1.5
1.0
0.5
0.0
20250414-maldi-pos-444.32-20_0_C15_000001.d: +MS2(qCID 444.32149)
444.32149
385.24808
-59.0735
17OH-Progesterone + Girard T
-59.0735
N
+
H
N
N
O
HO
H
H
H
O
200
400
600
800
1000
1200
1400
1600
1800
m/z
20250414-maldi-pos-444.32-20_0_C15_000001.d: +MS2(qCID 444.32149)


F

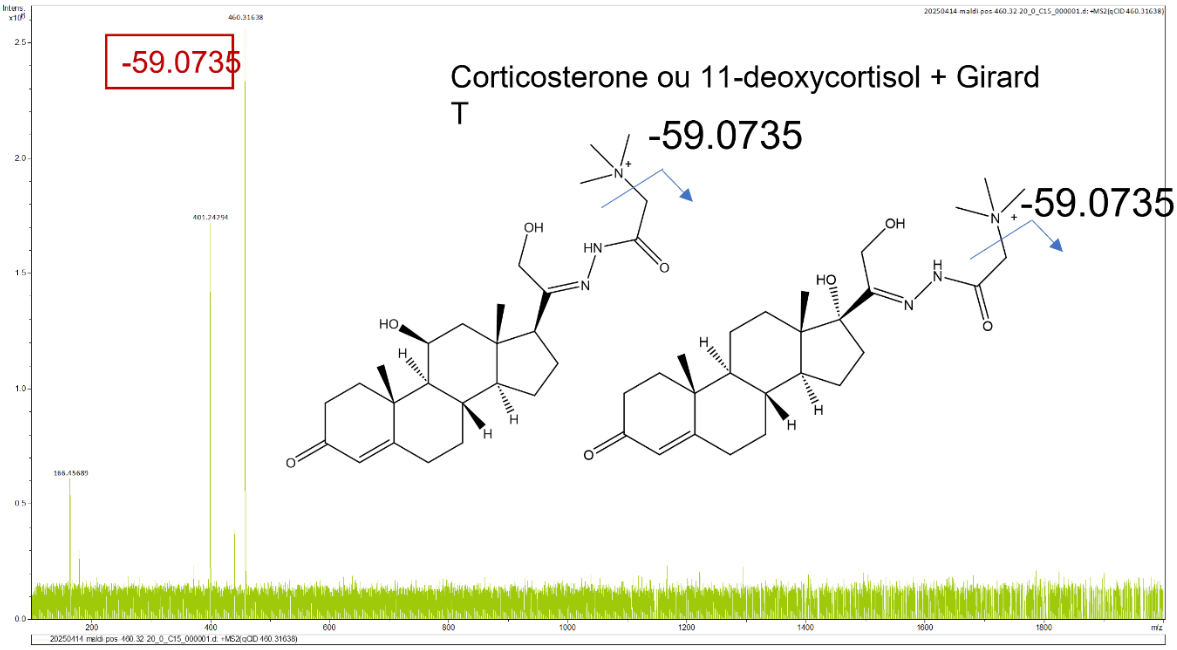

Intens.
$x10^6$
2.5
2.0
1.5
1.0
0.5
0.0
20250414-maldi-pos-460.32-20_0_C15_000001.d: +MS2(qCID 460.31638)
460.31638
401.24294
166.45689
-59.0735
Corticosterone ou 11-deoxycortisol + Girard T
-59.0735
N
+
OH
HN
N
O
HO
H
H
H
O
-59.0735
N
+
OH
H
N
N
O
HO
H
H
H
O
200
400
600
800
1000
1200
1400
1600
1800
m/z
20250414-maldi-pos-460.32-20_0_C15_000001.d: +MS2(qCID 460.31638)

G

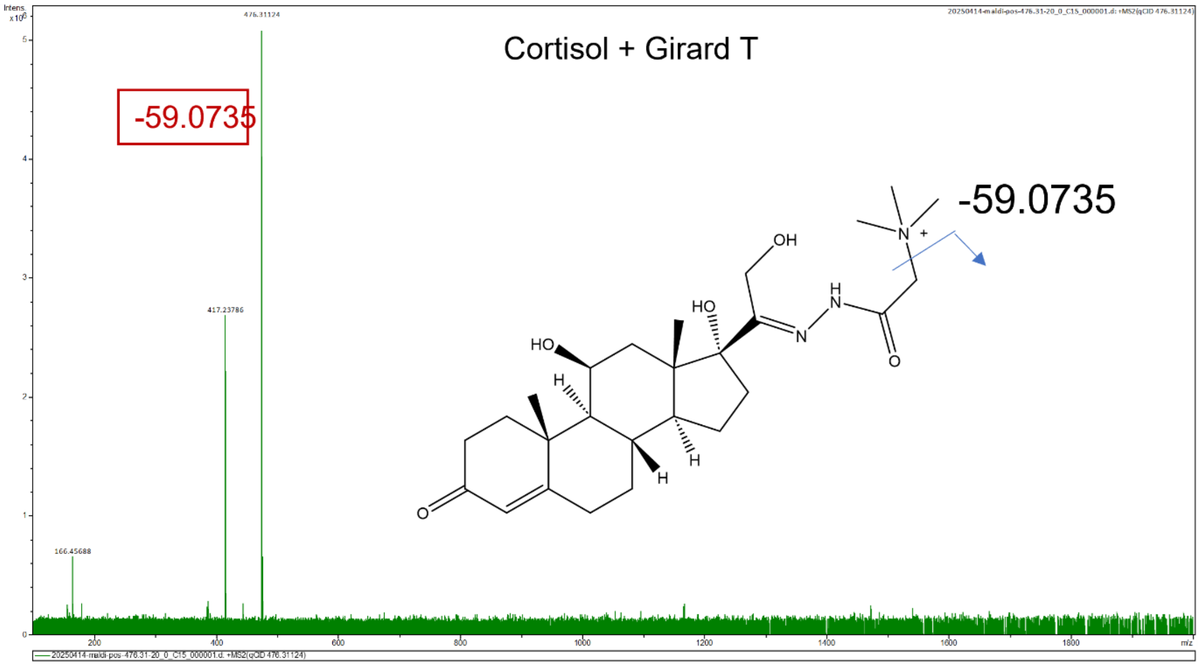


**Figure S5.** In situ MS/MS confirmed the proper derivatization of steroid molecules with Girard T reagent with the typical neutral loss 59.0735 uma.

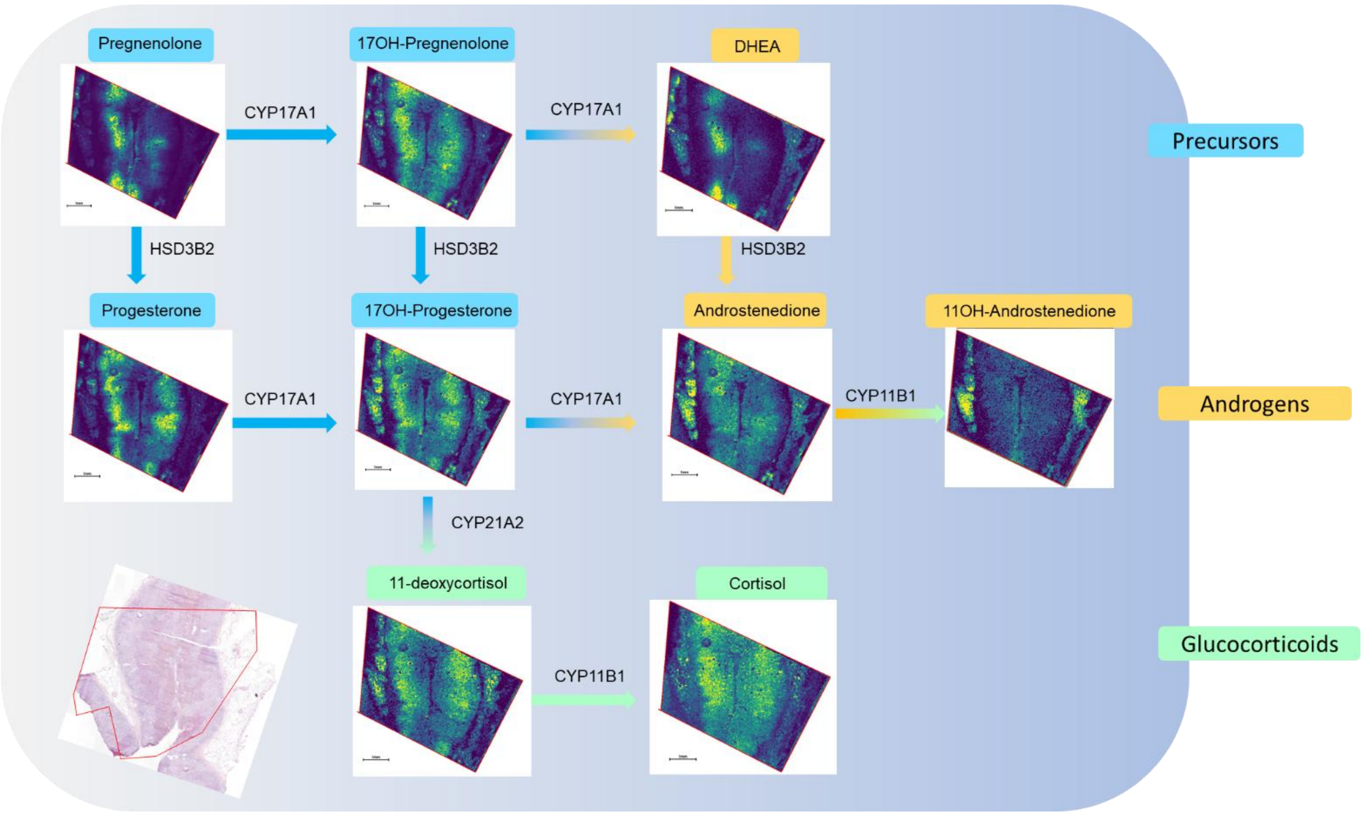


**Figure S6.** MALDI-FT-ICR imaging of steroids detected under their Girard P-derivatized form on a normal adrenal section (sample 2). Steroid names indicate the proposed predominant contributors to the corresponding molecular-formula signals, based on adrenal steroid biology and published tissue concentrations. These signals may include contributions from unresolved isomers, as listed in Table 1; the annotations do not imply isomer-specific identification.

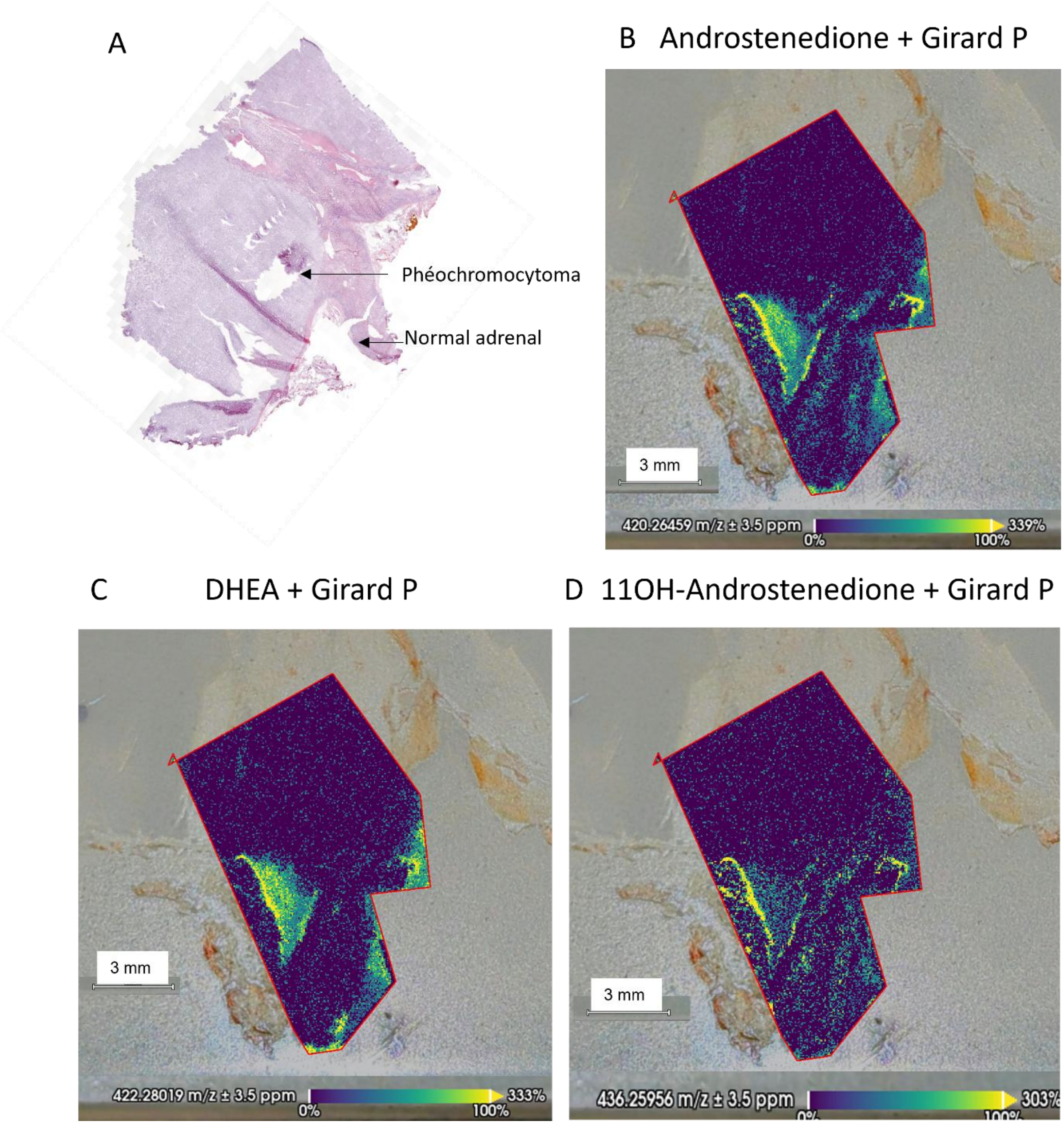

A
Phéochromocytoma
Normal adrenal
B Androstenedione + Girard P
3 mm
420.26459 m/z ± 3.5 ppm
0%
100%
339%
C DHEA + Girard P
3 mm
422.28019 m/z ± 3.5 ppm
0%
100%
333%
D 11OH-Androstenedione + Girard P
3 mm
436.25956 m/z ± 3.5 ppm
0%
100%
303%

E Progesterone + Girard P

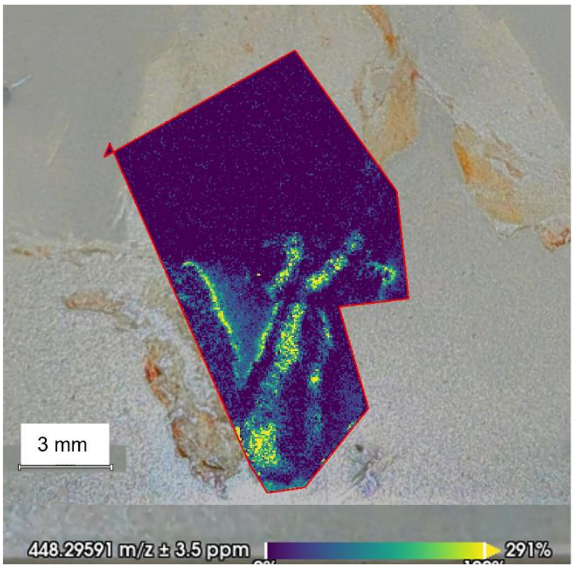


F Pregnenolone + Girard P

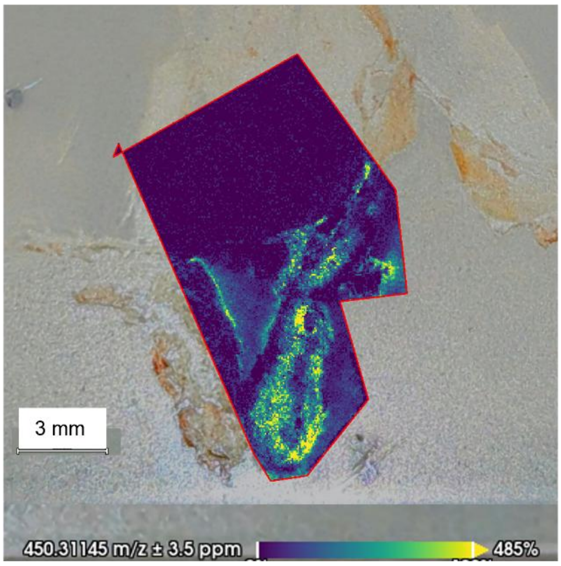


G 17OH-Progesterone + Girard P

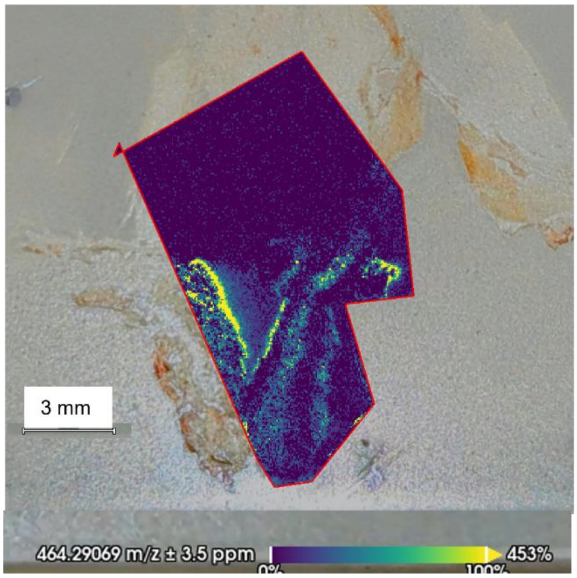


H 17OH-Pregnenolone + Girard P

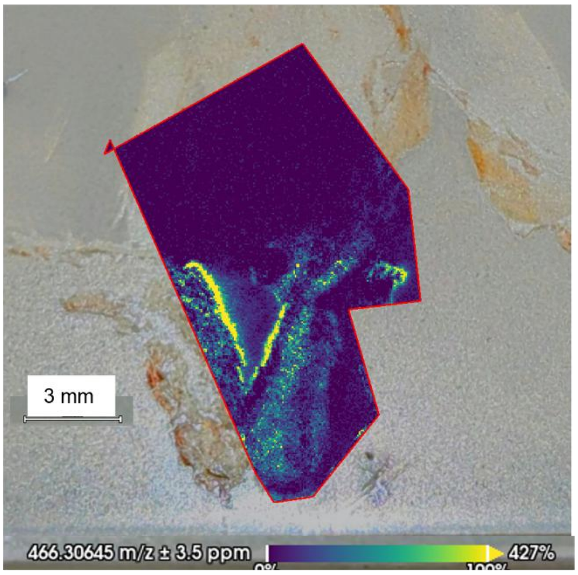

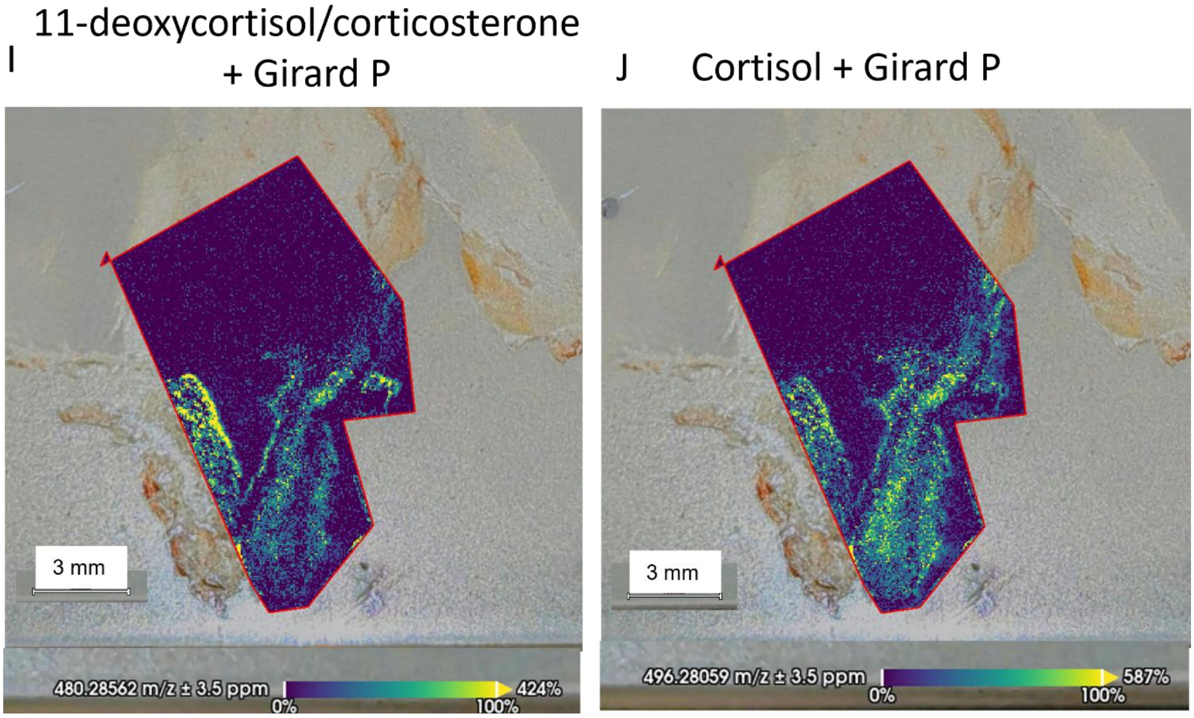


**Figure S7.** MALDI-FT-ICR imaging of steroids on a pheochromocytoma tissue sample (sample 3) after Girard P derivatization and CHCA matrix deposition. Pheochromocytoma tissue yielded no detectable steroid ions, whereas the adjacent normal adrenal cortex on the same section displayed the expected steroid signals
